# Molecular basis and functional implications of calcium cooperativity of synaptic vesicle fusion in sensory hair cells

**DOI:** 10.64898/2026.12.07.771878

**Authors:** Norbert Babai, Constantin Cretu, Abigail Trebilcock, Natalia Evdokimova, Gülüm Asnaz, Klara Esch, Han Chen, Daniel Owrang, Lina Maria Jaime Tobon, Barbara Vona, Ursula Fünfschilling, Carolin Wichmann, Nicola Strenzke, Tobias Moser

## Abstract

Otoferlin, a multi-C_2_-domain protein of inner hair cells (IHCs) affected by human deafness mutations, serves as a candidate Ca^2+^-sensor for coupling Ca^2+^ influx to synaptic vesicle (SV)-fusion. Here we used cryogenic electron microscopy to determine the structure of full-length human otoferlin. We elucidated the structural basis of Ca^2+^ and lipid binding as well as structural consequences of *OTOF* missense mutations. Analysis of single IHC synapses of otoferlin mutant mice assessed the effects of increasingly impairing Ca^2+^-binding to the C_2_D domain: Ca^2+^ cooperativity of SV release was gradually reduced from *4.0* to 3.5 and 3.0 upon disrupting one and two Ca^2+^ binding sites. The ensuing decrease of release probability impaired synaptic sound encoding by spiral ganglion neurons despite largely intact SV-replenishment in IHCs. Our data link Ca^2+^ binding by otoferlin to Ca^2+^-cooperativity of IHC-exocytosis that is required for efficient synaptic sound encoding.

**Teaser:** Human protein structure and mouse auditory physiology reveal mechanisms of Ca^2+^ binding by otoferlin and its impact on synaptic sound encoding.

## Introduction

Hearing relies on faithful synaptic transmission of sensory IHCs to spiral ganglion neurons (SGNs) (*1*–*3*). This task imposes exceptional demands on presynaptic function: SVs must fuse with sub-milliseconds precision and sustain release rates of hundreds of SVs per second. IHCs employ ribbon-type active zones (AZs) with an unconventional molecular machinery centred around the voltage-sensing Ca_V_1.3 channels and the Ca^2+^-binding multi-C_2_-domain protein otoferlin. Loss-of-function mutations in *OTOF* cause DFNB9 auditory synaptopathy, underscoring the central role of otoferlin in synaptic sound encoding (*4*–*6*). *OTOF* also has become the target of the first corrective inner ear gene therapy (*7*–*11*) that was recently approved by the FDA. Yet, many aspects of its function in normal hearing and dysfunction in *OTOF* related auditory synaptopathy remain to be elucidated.

Otoferlin was originally identified as indispensable for exocytosis at auditory ribbon synapses (*5*), and subsequent work implicated it in several steps of the SV cycle upstream (*6*, *12*–*16*) and downstream (*17*–*19*) of SV fusion (*20*). Biochemical, proteomic and structural studies showed that otoferlin binds Ca²⁺, phospholipids, and putative other components of the fusion machinery (*5*, *16*, *21*–*23*), supporting the hypothesis that it may act as the Ca²⁺ sensor of release in IHCs. Yet, the assignment of Ca^2+^ sensor for fusion function has remained difficult because otoferlin mutations often perturb multiple steps of the SV cycle simultaneously. For example, I514T (C_2_C, modelling human I515T missense mutant (*6*)), D515/517A (disrupting C_2_C Ca^2+^ binding, (*15*)) and D1772G (C_2_G ‘*pachanga’*, (*12*)) *Otof* mouse mutants revealed impaired SV replenishment resulting in auditory fatigue, likely related to reduced otoferlin abundance and impaired otoferlin function. SV replenishment more critically depends on otoferlin domain completeness (*24*) and abundance than SV fusion (*7*, *12*, *25*). Recent cryo-electron microscopy of mouse otoferlin and molecular dynamics simulations began to reveal how otoferlin binds Ca^2+^ and engages membranes likely mediating SV tethering, docking and fusion (*16*). Otoferlin was shown to bind nine Ca^2+^ ions involving the C_2_C, C_2_D, C_2_F and C_2_G domains. Otoferlin’s membrane interactions were Ca²⁺-dependent and majorly involve C_2_B–C_2_G domains; they close the ring-like conformation thereby pulling SV and AZ membranes closely together. Yet, a structural analysis of full-length, ideally human, otoferlin remained to be performed. Here we employed cryo-electron microscopy to solve the structure of full-length human otoferlin and to elucidate the structural impact of *OTOF* missense mutations.

The identification of the structural basis of Ca^2+^ binding inspires a careful physiological analysis of otoferlin variants with impaired Ca^2+^ binding. Hair cell exocytosis has long been known to depend supralinearly on Ca^2+^ (*15*, *26*–*29*). Classical membrane capacitance recordings, including with Ca^2+^ uncaging (*12*, *26*, *29*), suggested that fusion requires cooperative binding of approximately three to five Ca²⁺ ions dependent on the precise experimental approach (*26*, *27*, *29*). The low affinity of the Ca^2+^ sensor of IHC exocytosis (threshold [Ca^2+^] ∼10 µM, first-step K_D_ ≈ 78 µM, (*26*)) and the millimolar presence of endogenous high affinity mobile Ca^2+^ buffers parvalbumin, calretinin and calbindin (*30*, *31*) likely uncouple SV exocytosis from non-synaptic lower concentration Ca^2+^ signals including mechanotransduction. Recent analysis of three *Otof* mouse lines (*Otof^D1060A^*, *Otof^D990A^*, *Otof^D990/996A^*) with progressive impairment of Ca^2+^ binding by the C_2_D domain revealed altered synchronous exocytosis and synaptic sound encoding, whereby the severity of the effect depended on the aspartate residue targeted (*16*). A preliminary analysis of the Ca^2+^ cooperativity of IHC exocytosis using capacitance recordings indicated a reduced Ca^2+^ cooperativity in the *Otof^D990A^* mutant suggesting that otoferlin may indeed serve as Ca^2+^ sensor (*16*).

Here we performed pre- and postsynaptic recordings from IHC synapses of *Otof^D1060A^*, *Otof^D990A^*, and *Otof^D990/996A^* mice after the onset of hearing to test whether Ca²⁺ binding to otoferlin provides the molecular basis for Ca^2+^ cooperativity of SV release. Disrupting C_2_D Ca²⁺-binding sites gradually reduced Ca²⁺ cooperativity of SV release providing direct evidence that otoferlin functions as the Ca^2+^ sensor of fusion. *Ex* vivo and *in vivo* recordings from single synapses indicated reduced release probability while SV replenishment was largely maintained. This resulted in longer synaptic delay and impaired sound-onset coding evident in the *Otof*^D990A^ and *Otof^D990/996A^* mutants. Together, this study provides new structural insights into otoferlin, directly links Ca²⁺ binding by otoferlin to the steep Ca²⁺ dependence of SV fusion and clarifies how the Ca^2+^ binding properties of the IHC release sensor supports faithful auditory signaling.

## Results

### Cryo-EM structure of full-length human otoferlin in the lipid-bound closed state

In our recent structural characterization of a soluble mouse otoferlin construct (residues 216-1931), we observed that, although four C_2_ domains (C_2_C, C_2_D, C_2_F, and C_2_G) coordinate a total of nine Ca^2+^ ions, only the N-terminal C_2_B, which does not bind Ca^2+^, and the C-terminal C_2_F-C_2_G domains, each binding three Ca^2+^ ions, established contacts with strongly anionic lipid nanodiscs (*16*). Therefore, Ca^2+^-binding to otoferlin’s C_2_C and C_2_D does not obligatorily drive their membrane interaction, even though they were found capable of engaging the membrane in molecular dynamics simulations (*16*). This might indicate a complex membrane binding and cycle. In contrast, myoferlin and dysferlin engage lipid bilayers through an extended membrane interface, involving the C_2_A-C_2_G domains and accessory lipid-binding motifs (*32*–*34*). We, therefore, hypothesized that the characteristic membrane arrangement of otoferlin observed in the cryo-EM structures might arise from (i) the expression construct used, which lacked the membrane proximal and transmembrane helix, (ii) the lipid bilayer composition, particularly the presence of PI(4,5)P_2_, which promotes C_2_G membrane engagement (*22*, *35*), or (iii) reflect an intrinsic structural adaptation or stage-defining membrane pose of otoferlin. To distinguish among these possibilities, we first sought to determine the structure of full-length human otoferlin in its membrane-bound state (**Fig. 1, Table S1, and Fig. S1**). To understand how human otoferlin is organized and senses Ca^2+^ to remodel lipid membranes, we first purified the canonical full-length isoform (residues 1-1997) and reconstituted its complex with an MSP2N2-based anionic lipid nanodisc. We then obtained a ∼2.63 Å cryo-EM structure of the human otoferlin-nanodisc complex in the presence of Ca^2+^.

**Figure 1.**
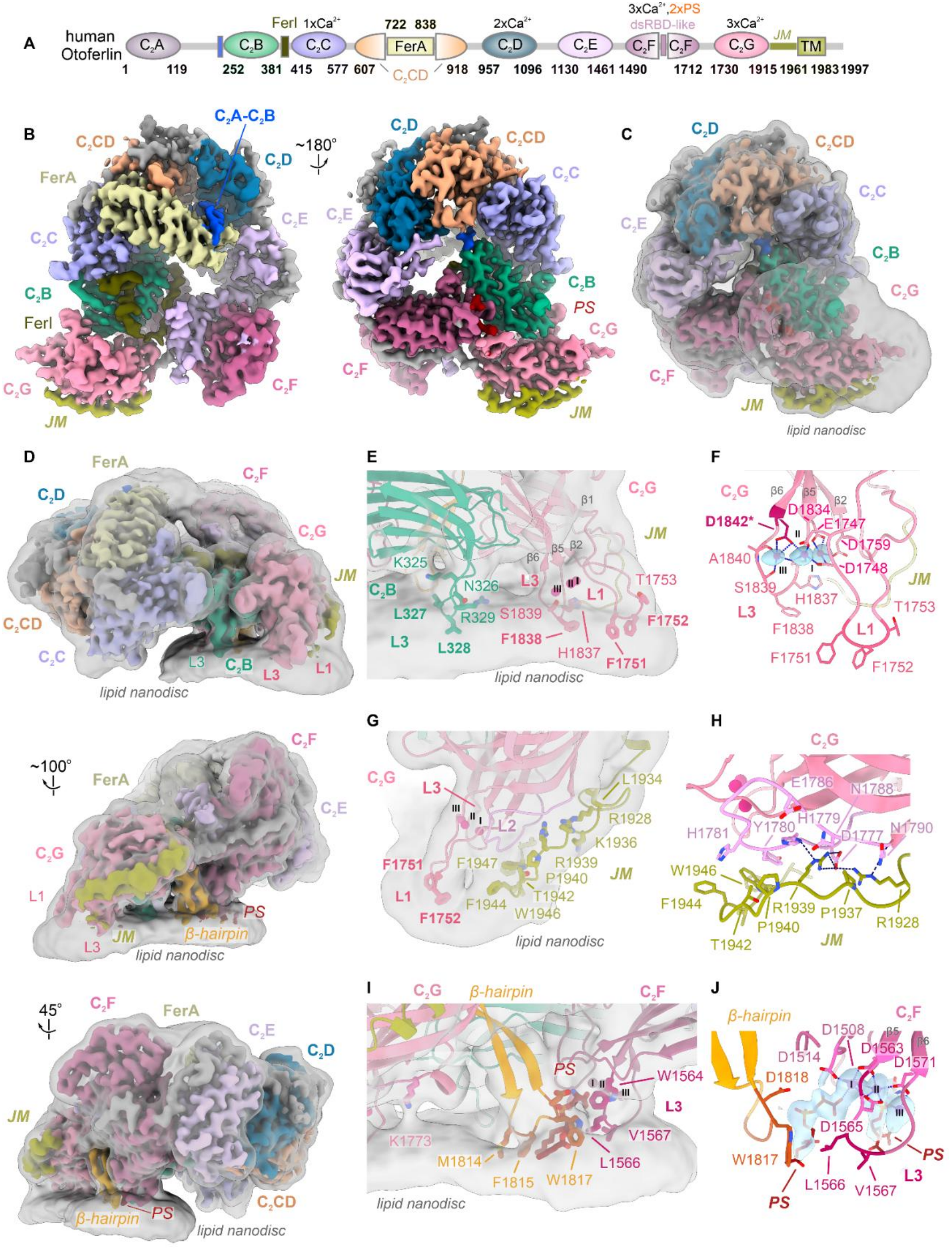
Cryo-EM structure of full-length human otoferlin in complex with an anionic lipid nanodisc. **A.** Schematic representation of the domain composition of human otoferlin (canonical isoform), guided by the resolved cryo-EM structure in the closed state. Otoferlin’s C_2_ domains, the modelled FerI, FerA, and dsRBD (double-stranded RNA binding domain)-like) motifs, and the juxtamembrane (JM) and transmembrane (TM) regions are indicated. **B.** Cryo-EM map of human otoferlin trapped in the closed state, shown in two orientations. The map is coloured after the modelled domains and motifs indicated in (A). Compared with previously reported soluble otoferlin structures (*16*), the cryo-EM map of full-length human otoferlin enabled modelling of the membrane-proximal JM region (olive), which interacts with the convex surface of the C_2_G domain and inserts into the lipid nanodisc. The resolved C_2_A-C_2_B linker (blue) engages the FerA motif, as observed in soluble mouse otoferlin (216-1931), whereas the FerI motif is surrounded by the C_2_F, the anchor loop of C_2_E, C_2_G, and the N-terminal C_2_B domain. The two, nanodisc-derived PS (phosphatidylserine) molecules, bound at the interface between the β-hairpin of C_2_G and the L1-L3 loops of C_2_F (right panel), are coloured red. **C.** Full-length human otoferlin interacts with anionic lipid nanodiscs through the C_2_B and C_2_F-C_2_G domains. The consensus cryo-EM map of human otoferlin is coloured after the key structural motifs, as in B. A Gaussian-filtered, transparent map is contoured around the consensus map to visualize the nanodisc density. The N-terminal C_2_B, the Ca^2+^-binding C_2_F and C_2_G domains, and the resolved JM region (residues 1916-1948) concomitantly engage the nanodisc membrane. Conversely, the Ca^2+^-binding C_2_C and C_2_D domains do not interact with the lipid nanodisc. **D.** Full-length otoferlin interacts with anionic lipid membranes, lacking PI(4,5)P_2_, through the C_2_B, C_2_F-C_2_G, and the JM motif. The cryo-EM maps are depicted as in C, in three orientations. C_2_B (green) binds the nanodisc membrane through its amphipathic L3 loop. C_2_G (pink) and the JM form a second membrane-binding module. C_2_G engages the lipid membrane via its Ca^2+^-binding L1 and L3 top loops and the β-hairpin motif (residues 1805-1825). The JM motif folds onto the convex side of C_2_G, interacts with C_2_G’s L2 loop, and inserts into the nanodisc bilayer close to C_2_G’s L3 loop. The β-hairpin of C_2_G and C_2_F’s L1-L3 loops form the third composite membrane-binding module of otoferlin, with two PS molecule recruited at their interfaces. **E.** The lipid membrane interfaces of the human C_2_B and C_2_G domains. Otoferlin residues that insert into or establish contacts with the nanodisc bilayer are indicated. The hydrophobic L328 residue of C_2_B and the aromatic residues F1751 (L1), F1752 (L1), and F1838 (L3) of C_2_G insert deeply into the lipid bilayer. The positively charged residues K325 and R329 of C_2_B, together with H1837 (L3) of C_2_G, occupy membrane peripheral positions and may interact with phospholipid headgroups. **F.** Ca^2+^-coordination by the human C_2_G. A normalized F_o_-F_c_ omit map (contoured at 4.5σ) is shown around the three modelled Ca^2+^ ions of the C_2_G domain. The Ca^2+^-coordinating residues are shown as sticks, and coordination bonds are represented by dashed lines. The Ca^2+^-coordinating residue D1842 (L3 loop), affected by the patient substitution p. D1842N, is highlighted in purple and marked with an asterisk. **G.** The JM motif of human otoferlin interacts with both the convex surface of C_2_G and the lipid membrane, forming a composite membrane binding module together with the C_2_G core. The membrane-binding residues of the JM motif and the L1 loop of C_2_G are indicated, with the cryo-EM map depicted as in D. The resolved JM motif interacts primarily with the L2 loop of C_2_G, which is exposed on the convex surface of the domain. **H.** Polar contacts between the JM motif and the L2 loop of human C_2_G. Otoferlin residues facing or located near the JM-C_2_G interface are shown as sticks. Selected polar interactions between the JM region and L2 loop of C_2_G are represented by dashed lines. **I.** The β-hairpin motif of C_2_G and the human C_2_F domain form a composite membrane-binding module that defines a phospholipid recognition pocket. The β-hairpin of C_2_G interacts with the nanodisc membrane through several hydrophobic residues located at its tip (M1814, F1815, W1817). Residues W1817 and D1818 of the β-hairpin, together with W1564 and L1566 of the L3 loop of C_2_F, frame a Ca^2+^-sensitive phospholipid binding pocket at the interface between the C_2_F and C_2_G domains. **J.** Ca^2+^-sensitive phospholipid binding by human C_2_F. A normalized F_o_-F_c_ omit map is contoured (2.9σ) around the three coordinated Ca^2+^ ions and two PS molecules modelled into the cryo-EM map of human otoferlin. The Ca^2+^-coordinating and PS-binding residues are shown as sticks.

Consistent with our recent structures (*16*, *34*), the seven resolved C_2_ domains of human otoferlin (C_2_B-C_2_G) adopt a closed conformation in the presence of a lipid membrane (overall root mean square deviation of 1.78 between human and mouse otoferlin, **Fig. S2A**). In the closed conformation, the N-terminal C_2_B domain, the ferlin core module (C_2_C-C_2_D), C_2_E, and the membrane proximal domains (C_2_F-C_2_G) form a ring-like assembly stabilized by complex inter-C_2_-domain contacts (**Fig. 1 A-C**). However, compared with the mouse structures (*16*), the membrane-binding C_2_G domain is displaced by 5 Å to engage the lipid nanodisc (**Fig. S2A**). This local domain movement may be driven by the juxtamembrane region (JM, residues 1916-1948), which connects C_2_G to the transmembrane α-helix, and is accompanied by local displacements of C_2_B (by 2 Å) and C_2_F (by 2.5 Å). The N-terminal otoferlin residues, including the C_2_A and the downstream linker yet excluding the C_2_A-C_2_B region (residues 226-251), the four-helix bundle of FerA and C_2_D, are likely dynamic and could not be modelled into the cryo-EM map (**Fig. 1 A-C**). The accessory structural motifs (FerI, FerA, and the anchor loop of C_2_E), connecting the resolved C_2_ domains, appear to stabilize the lipid-bound conformation, as observed in other ferlin structures (**Fig. 1 A-C and Fig. S2A**).

Full-length human otoferlin engages the lipid membrane, which lacks PI(4,5)P_2_, through a multipartite interface formed by the N-terminal C_2_B and the C-terminal C_2_F-C_2_G, whereas the C_2_C-C_2_E do not contact the lipid bilayer, despite the C_2_C and C_2_D collectively coordinating three Ca^2+^ ions. The membrane-interacting motifs of C_2_B (C_2_B L3 loop), C_2_F (C_2_F L3 loop), and C_2_G (L1 and L3 loops and the β-hairpin) are positioned in a common plane and distributed across three membrane insertion points (**Fig. 1D**). The membrane-proximal C_2_G domain forms the largest membrane interface and presents its concave surface, top loops, and β-hairpin motif to face the nanodisc, while simultaneously engaging the resolved JM region on its convex surface via the L2 loop (**Fig. 1E-H**). These combined anchoring points orient C_2_G at an angle of ∼73° between the domain’s longitudinal axis and the nanodisc plane. Our structure indicates that human C_2_G both coordinates three Ca^2+^ ions and inserts into the lipid membrane at a site defined by the Ca^2+^-binding L1 and L3 loops and the membrane-binding residues of the JM region (**Fig. 1E-F**). At this insertion site, the longer L1 loop coordinates two Ca^2+^ ions (through D1748, E1747, and D1759) and projects its tip into the nanodisc bilayer, where the aromatic residues F1751 and F1752 are deeply embedded, while T1753 is positioned close to the membrane (**Fig. 1F**). Importantly, these membrane-inserting residues F1751 and F1752 of the amphiphilic L1 loop of C_2_G are unique to otoferlin and are not conserved in human dysferlin or myoferlin (*34*). The shorter L3 loop also coordinates two Ca^2+^ ions, through D1834, D1836, S1839, D1842, and the backbone carbonyl groups of A1835 and A1840, and, consistent with biochemical studies of the isolated domain (*22*, *35*), inserts the aromatic residue F1838 (mouse F1833) into the lipid membrane, possibly aided by the flanking H1837 and S1839 residues. Interestingly, the membrane-inserting residues of L1 (F1751 and F1752), L3 (F1838), and the JM region (F1947 and L1948; see below) adopt a nearly planar arrangement, which may determine the overall orientation of C_2_G and contribute to the tilted conformation of the ferlin ring, observed in the absence of PI(4,5)P_2_ (**Fig. 1C-D**).

The JM region folds against the convex surface formed by β1, β4, and β8 strands of C_2_G and interacts with the L2 loop of C_2_G before inserting several hydrophobic residues (F1944, I1945, W1946, F1947, and L1948) into the nanodisc membrane (**Fig. 1G-H**). The interface between the JM region and the L2 loop involves a salt-bridge network between the R1928 and R1939 residues, and the D1777 and H1779 residues of C_2_G, respectively (**Fig. 1G-H**). Together with additional polar contacts and hydrophobic interactions, the JM-C_2_G interface encompasses a total area of ∼1050 Å^2^. These interactions appear to guide otoferlin’s C-terminal region and its transmembrane helix toward the lipid membrane and the loop L1 of C_2_G (**Fig. 1H**).

Although attempts to locate the transmembrane helix through masked classification were unsuccessful, our AlphaFold-guided modelling (**Fig. S2C-D**) and unassigned, low-resolution cryo-EM density features suggest that the transmembrane helix inserts into the lipid bilayer in close proximity to the C_2_G loops and the JM region, with only 13 residues remaining between the C-terminal extended α-helix and the otoferlin cytosolic motifs. Therefore, the folding of the 43-residue-long JM region onto the convex surface of C_2_G reduces the predicted end-to-end distance from ∼43 Å in the free linker conformation to ∼19 Å in the bound state (*36*). Ca^2+^-sensitive shortening of the distance between the transmembrane helix and the C_2_A-C_2_B domains of Syt1 has been reported previously and attributed to intramolecular folding of the linker or its interactions with anionic lipids (*37*, *38*). In human otoferlin, folding of the JM region is mediated by interactions with C_2_G and is also likely driven by the Ca^2+^-dependent membrane positioning of this domain, which would enable the concomitant insertion of the linker’s C-terminus and the amphipathic L1 and L3 loops of C_2_G (**Fig. 1G-H**).

As observed in mouse otoferlin structures, two additional membrane insertion points are provided by the C_2_B and C_2_F domains (**Fig. 1D-E and I-J**). The C_2_B domain interacts with the lipid bilayer Ca^2+^-independently through its long amphipathic L3 loop, which contains two conserved hydrophobic residues (L327 and L328) at its tip (**Fig. 1E**). These residues insert into the lipid membrane and are flanked by two positively charged residues (K325 and R329), consistent with a Ca^2+^-independent membrane interaction (**Fig. 1E**). Similar to C_2_G, C_2_F coordinates three Ca^2+^ ions through two aspartate residues in the L1 loop (D1508 and D1514), three aspartate residues in the L3 loop (D1563, D1565, and D1571), and the backbone carbonyl oxygen atoms of W1564 and T1569 (**Fig. 1I-J**). The bound Ca^2+^ ions promote the recruitment of two PS molecules from the nanodisc, which may be displaced from the lipid bilayer upon the combined membrane insertion of the hydrophobic L1566 and V1567 residues of the C_2_F L3 loop and the β-hairpin of C_2_G (**Fig. 1I-J**). The latter motif projects two aromatic residues (F1815 and W1817) and a hydrophobic residue (M1814) into the lipid bilayer. Moreover, residues S1816, W1817, and D1818 of the β-hairpin, together with residues Y1532, S1534, K1535, and W1564 of C_2_F, define the characteristic Ca^2+^-sensitive PS-binding pocket observed at the C_2_F-C_2_G interface in otoferlin structures (**Fig. 1J and Fig. S2E-F**).

### Structural consequences of otoferlin patient substitutions

The availability of a high-resolution structure of full-length human otoferlin (**Fig. 1**), which resolves additional structural motifs, Ca²⁺- and phospholipid-binding sites, now allows us to map the *OTOF* mutations onto the experimental structure and assess their potential structural consequences. Although >300 *OTOF* variants have been classified as pathogenic or likely pathogenic, occurring in either homozygous or compound heterozygous form, the pathogenicity of many additional identified substitutions remains unclear. This complicates the development of optimal genotype–phenotype-based diagnostic guidelines and the prioritization of patients for future gene therapy (*39*). Going beyond sequence-based annotations (ClinVar) and computational prediction tools such as AlphaMissense (*40*), the availability of an experimental full-length otoferlin structure, protein language models and neural networks trained to predict the native-state compatibility of amino acid residues at specific sequence positions allow us to estimate changes in protein stability upon residue substitution more reliably, based on the established ΔΔG° metrics (*41*). This approach enabled us to evaluate reported *OTOF* patient variants according to their predicted effects on protein stability, better rationalize their structural consequences, and offers to relate these predictions to the associated patient phenotypes.

Based on these analyses, the reported otoferlin patient substitutions can be divided into three structural classes (**Fig. 2C**). The first class comprises highly destabilizing substitutions (predicted ΔΔG°>2.0 kcal/mol), which typically affect residues located within the hydrophobic cores of C_2_ domains or highly conserved glycine residues. Substitution of hydrophobic residues and glycine with polar (p.I515T, p.I1573T, and p.P1628T) or charged residues (p.V1498E, p.G1764R, and p.G1845E) is predicted to disrupt conserved hydrophobic interactions with neighbouring core residues. As these residues are not located close to the Ca^2+^- or phospholipid-binding sites, their substitution is more likely to compromise domain folding and/or overall protein stability. This mechanism may explain the temperature-sensitive component of the well-characterized p.I515T patient variant (*42*, *43*): I515 projects from the β4 strand of C_2_C and establishes hydrophobic interactions with L532 and M495 (**Fig. 2C**). Substitution with a polar threonine is therefore expected to disrupt these interactions (**Fig. 2C**). The closely positioned L517 residue (**Fig. 2C**) participates in the same hydrophobic core network within C_2_C, forming interactions with F460, I520, and P490. Its substitution with proline in patients (p.L517P) is therefore also likely to compromise these hydrophobic contacts. Our structure also provides a structural explanation for the p.I1573T substitution, which has recently been modelled in mice (*25*). I1573 is buried within the hydrophobic core of C_2_F (**Fig. 2C**), where it establishes hydrophobic contacts with L1504. Its substitution with threonine is therefore likely to compromise domain folding. This interpretation is consistent with the reduced otoferlin expression levels observed at the basolateral membranes of inner hair cells (IHCs), suggesting a protein stability defect rather than the previously proposed impairment of Ca^2+^ binding. The highly destabilizing p.V1498E patient variant (predicted ΔΔG°∼3.5 kcal/mol), which also maps to the hydrophobic core of C_2_F, is expected to induce a similar structural defect (**Fig. 2C**).

**Figure 2.**
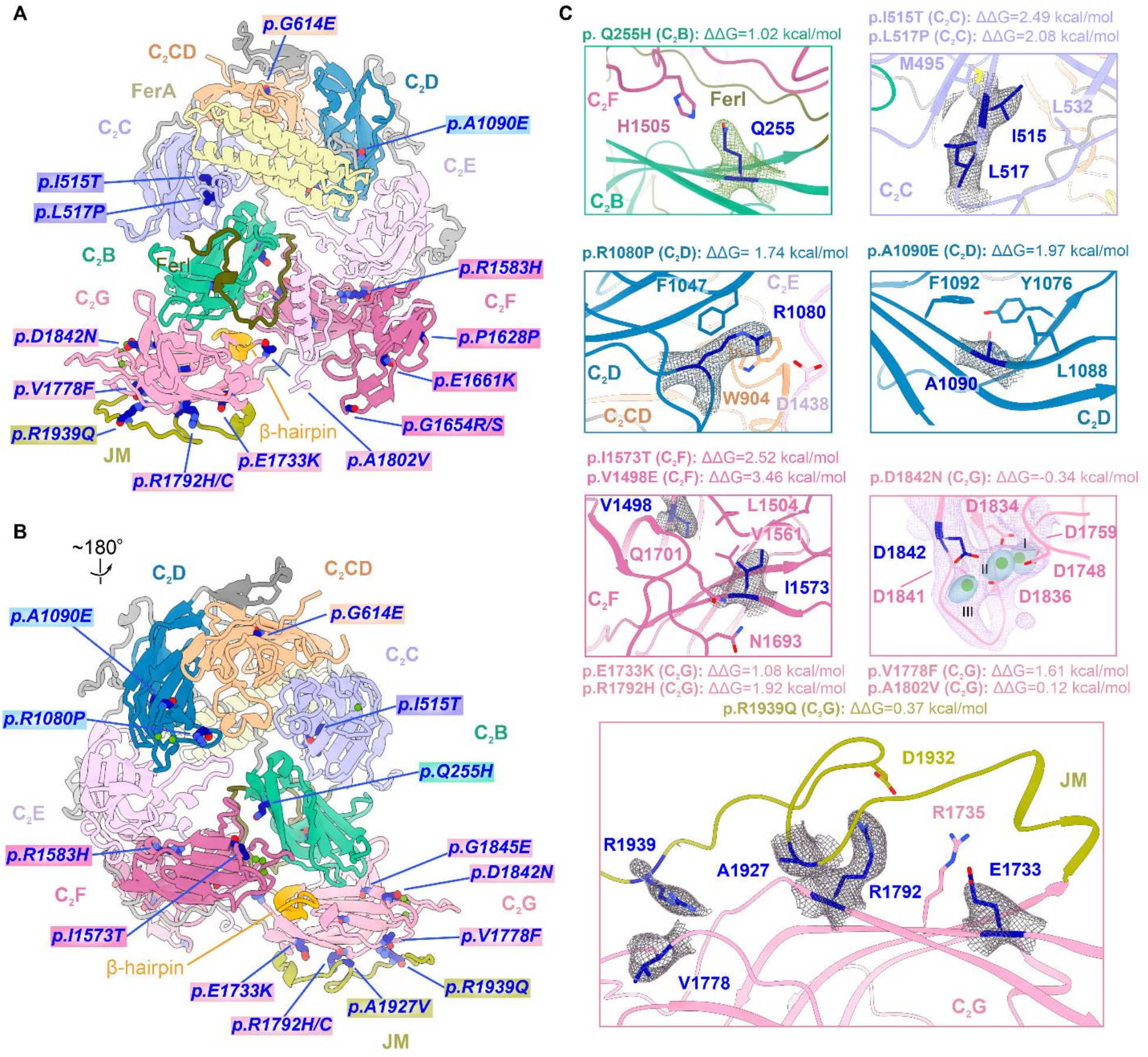
Structural consequences of selected otoferlin patient-associated substitutions revealed by the human otoferlin structure. **A-B.** Curated missense substitutions of human otoferlin mapped onto the cryo-EM-derived structure. The cryo-EM model is shown in two orientations. Substitutions predicted to have a destabilizing effect (ΔΔG>1.0 kcal/mol) are depicted as spheres and indicated according to the affected domain. Additional patient substitutions located within the juxtamembrane region (JM) or affecting Ca^2+^-binding sites (p.D1842N) are also indicated. Notably, 22 of 34 otoferlin substitutions (64.7%) are located within the C-terminal C_2_F-C_2_G and the JM motif, which engage the lipid bilayer in the otoferlin cryo-EM structure. **C.** Selected otoferlin mutation sites and their structural environments. The domain destabilizing effect (ΔΔG) of the depicted substitutions were predicted with ThermoMPNN (*41*) and the experimental cryo-EM-derived otoferlin structure. The cryo-EM density surrounding each affected residue is shown together with interacting or closely positioned (<4 Å) otoferlin sidechains.

The second structural class of variants comprises substitutions affecting residues exposed on the otoferlin surface or involved in tertiary domain interfaces (**Fig. 2C**). These substitutions are predicted to have less pronounced effects on protein folding and instead alter surface charge distribution or local residue interaction networks (**Fig. 2C**). This class includes charge-altering substitutions in C_2_B (p.Q255H, potentially affecting polar contacts at the C_2_B-C_2_F interface), C_2_F (p.E1661K, within the dsRBD-like motif), and C_2_G (p.E1733K, located at the interface between the domain and the JM region). In addition, several substitutions retain the overall charge or hydrophobic character of the original residue (p.R1583H in C_2_F and p.V1778F in C_2_G) but are nevertheless predicted to interfere with specific side-chain interactions (**Fig. 2C**). The p.G614E substitution, predicted to have a comparatively moderate destabilizing effect (ΔΔG° ∼1.6 kcal/mol), maps to the convex surface of the structural C_2_CD domain (β1 strand) within the Fer^core^ module, recently identified in ferlin cryo-EM structures. The β-strand conformation of G614 is stabilized by interactions with the adjacent aromatic residue F613. Substitution with a negatively charged glutamate is therefore likely to interfere with local side-chain interactions within the C_2_CD domain. However, the extent to which this substitution affects overall domain folding remains unclear, consistent with the association of G614E with only mild hearing impairment. Like G614E, the p.A1090E substitution in C_2_D also projects from the domain’s convex surface. However, given the presence of the stabilizing H965 residue facing the same surface of C_2_D, we predict no major structural impact for p.A1090E (**Fig. 2C**). Additional patient substitutions assigned to this structural class affect surface-exposed glycine residues such as in C_2_F (p.G1654R/S). The p.G1654R/S substitutions within the dsRBD-like motif of C_2_F are unlikely to directly affect otoferlin’s membrane-binding mechanisms, as this motif does not contribute to the membrane-binding interface. An interesting patient substitution in C_2_D, whose structural consequences could only be assessed using the experimental lipid-bound human otoferlin structure, is p.R1080P (**Fig. 2C**). Predicted to have a moderate destabilizing effect (ΔΔG° ∼1.7 kcal/mol), R1080 is located at the tertiary interface between C_2_D and C_2_E, where it forms a salt bridge with D1438 in the L4 loop of C_2_E. Substitution with proline is expected to disrupt this polar interaction and consequently weaken the C_2_D-C_2_E interface upon lipid membrane binding.

Finally, the third structural class comprises patient substitutions that, although not necessarily destabilizing protein folding *per se*, affect residues within functionally important structural elements and motifs of otoferlin. D1842 in the L3 loop contributes directly to the coordination of two Ca²⁺ ions. Accordingly, the p.D1842N variant is likely to impair Ca²⁺ coordination by C_2_G and, consequently, its membrane-binding properties, potentially also affecting SV docking kinetics. Consistent with these proposed functions, mice carrying the D1842A substitution (D1837A in mouse) are profoundly deaf due to a complete loss of IHC exocytosis (*44*). This precluded physiological testing of the Ca^2+^ sensor of fusion hypothesis and led us to focus on studying the effects of Ca^2+^ binding by the C_2_D domain (next section and (*16*)). Another group of substitutions assigned to this structural class maps to the resolved JM region or its interfaces with C_2_G (p.E1733K, p.R1892H, p.A1927V, and p.R1939Q). Substitution of these otoferlin residues may compromise interactions between the JM region and C_2_G, which are important for positioning the JM region towards the membrane surface and facilitating the formation of the composite C_2_G-JM lipid-binding interface. A more comprehensive list of curated patient substitutions and their predicted effects is provided in Table S2.

### Disruption of Ca²⁺ binding to the C_2_D domain progressively reduces the Ca²⁺ cooperativity of synaptic vesicle fusion

Next, we approached the Ca^2+^ sensor of exocytosis hypothesis through cell physiology in *Otof* mouse mutants with increasingly impaired ability of C_2_D to bind Ca^2+^. Our preliminary membrane capacitance recordings of the intrinsic Ca^2+^ dependence of IHC exocytosis in *Otof^D990A^* mice suggested a reduced Ca^2+^ cooperativity (*16*). Yet, shortcomings of these recordings - low sensitivity and summing across heterogeneous synapses - need to be considered and warrant analysis at the single synapse level (*45*). In order to scrutinize the intrinsic Ca^2+^ dependence of SV release at individual IHC synapses, we turned to paired pre- and postsynaptic whole-cell patch-clamp recordings in organs of Corti from mice after onset of hearing (**Fig. 3)**. They offer the sensitivity to faithfully measure the initial rate of release and its dependence on Ca^2+^ influx without confounding effects of depletion of the readily releasable SV pool (RRP) or SV replenishment (*28*, *46*, *47*).

**Figure 3.**
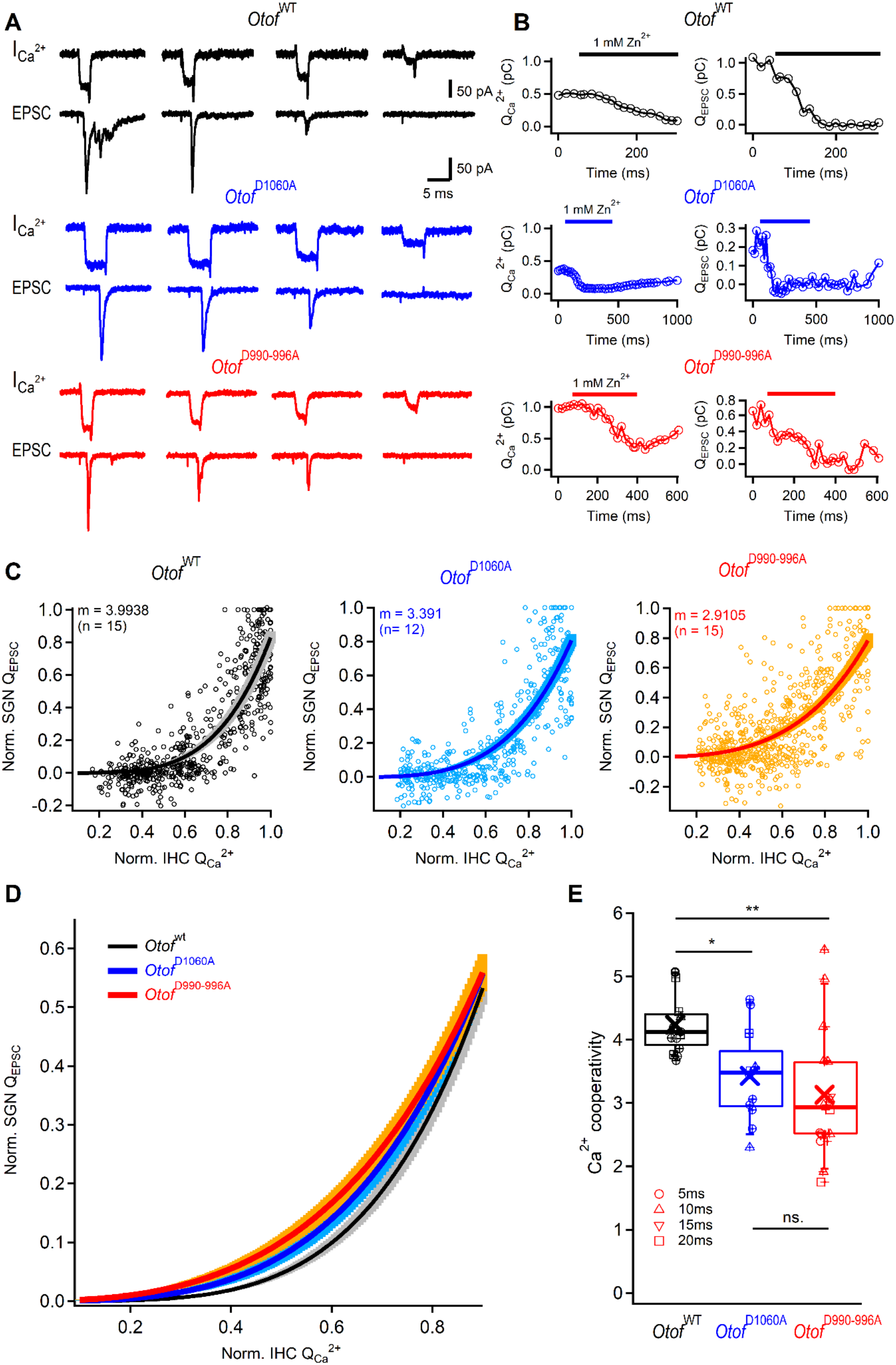
Impairing C_2_D Ca^2+^ binding reduces the intrinsic Ca^2+^ cooperativity of SV release. **A-B**. Slow perfusion of 1 mM Zn^2+^ reduced the amplitudes of IHC I_Ca2+_ and SGN EPSCs in the exemplary *Otof*^WT^, *Otof*^D1060A^, and *Otof*^D990-996A^ IHC – SGN synapses in response to brief depolarization pulses (to -17 mV, *Otof*^WT^: 5 ms, *Otof*^D1060A^: 10 ms, *Otof*^D990-996A^: 5 ms) that were separated by ∼20 s intervals. **A**. Illustration of I_Ca2+_ and EPSC traces before and during slow extracellular Zn^2+^ (1mM) perfusion. Trace order from the left to right reflects the timing of the application (before, shortly after start, during, and at the end of Zn^2+^ application). **B.** Integrated I_Ca2+_ (Q_Ca_) and integrated EPSCs (Q_EPSC_) as a function of experimental time for the synapses illustrated in panel A. **C**. Scatter plot of the normalized Q_EPSC_ vs. their corresponding normalized Q_Ca_. Dots shows individual data points of all the collected pairs (n). The solid line is a least-squares fit of a power function [Q_EPSC_=a(Q_Ca_)*^m^*] to the pooled normalized data, which revealed a supralinear relationship of neurotransmitter release with Ca^2+^ cooperativity *m.* Progressive reduction of Ca^2+^ binding to C_2_D decreased *m* values: WT > *Otof*^D1060A^ > *Otof*^D990-996A^ (though not reaching significance). Shaded area around the solid line shows the SEM of the fit functions. **D**. Overlay of the power fit functions of panel C without individual data points for better visibility. **E**. Box plot of *m* values obtained from fitting non-normalized data of individual synapses of *Otof*^WT^, *Otof*^D1060A^ and *Otof*^D990-996A^ mice (*m* = 4.23 ± 0.11, *m* = 3.42 ± 0.20, *m* = 2.98 ± 0.22, respectively). Duration of depolarizing pulses indicated by symbols. Statistical significance is indicated as follows: ns. not significant; * p < 0.05; ** p < 0.01.

We gradually reduced the Ca^2+^-influx elicited by 5, 10, 15 or 20 ms long depolarizations (to -17 mV) by slow bath perfusion of 1 mM Zn^2+^ (**Fig. 3A**) (*27*, *47*), which causes a rapidly flickering block of Ca^2+^ channels (*48*). As the Ca^2+^ channels flicker between conducting and blocked state, the fusogenic Ca^2+^ signal rapidly fluctuates. Exocytic delays of ≥ 1ms in experiments studying IHC exocytosis triggered by Ca^2+^ uncaging (*26*) and Ca^2+^ influx (*28*, *47*, *49*, *50*) suggest the kinetics of Ca^2+^ binding to the Ca^2+^ sensor will act as a temporal filter. Therefore, we assume that the release kinetics will reflect the temporally filtered fusogenic Ca^2+^ signal for which the whole-cell Ca^2+^ current (I_Ca_) can serve as a proxy. Clearly, given the marked AZ heterogeneity in IHCs (*51*–*53*), direct recordings of fusogenic Ca^2+^ signals would be ideal, but are technically not currently feasible (*54*). To address differences in voltage-dependence of presynaptic Ca²⁺ channel activation across the AZs, we maximized Ca²⁺ channel opening by applying a strong depolarizing step to −17 mV. Importantly, our analysis focused on the relative reduction in stimulus-evoked Ca²⁺ influx and the corresponding decrease in the integrated excitatory postsynaptic currents (EPSC), rather than on absolute Ca²⁺ signals or EPSC amplitudes (**Fig. 3B**).

This approach allowed us to isolate the functional contribution of otoferlin’s Ca²⁺-binding capacity to RRP release, independent of baseline differences in Ca²⁺ entry or synaptic strength. The postsynaptic responses to glutamate release evoked by 5-20 ms depolarizations are composed by individual, partially overlapping EPSCs (**Fig. 3A**) reflecting the highly stochastic release of few SVs from IHC AZs. To cope with the variability of EPSC size and waveform, we integrated the EPSCs (Q_EPSC_) and related it to the integrated whole-cell Ca^2+^ influx (Q_Ca_). To enable direct comparison across trials and genotypes, both Q_EPSC_ and Q_Ca_ were normalized to their respective mean values prior to Zn²⁺ application. This normalization allowed individual Q_EPSC_–Q_Ca_ pairs to be plotted and fitted (Q_EPSC_*=*a(Q_Ca_)*^m^*) together, facilitating the estimation of average Ca²⁺ cooperativity (*m*) for each genotype (**Fig. 3C, D**). Analysis of individual wild-type (WT) synapses revealed a Ca^2+^ cooperativity *m* of 4.23 ± 0.11 (**Fig. 3E**, n = 15 synapses), close to the *m* = 4.2 of our previous analysis performed at more physiological conditions (*47*). Partial disruption of C_2_D Ca^2+^ binding in *Otof^D1060A^* mutants causes a subtle but significant reduction of *m* to 3.42 ± 0.20 (**Fig. 3E**, n = 12 synapses, p < 0.05 for comparison to *Otof*^WT^). In contrast, full disruption of C_2_D Ca^2+^ binding in *Otof^D990/996A^* mutants reduced *m* to 2.98 ± 0.22 (**Fig. 3E**, n = 15 synapses, p < 0.01 for comparison to WT, not significantly different from *Otof^D1060A^*). The non-normalized data of the individual synapses are provided in **Fig. S3-S5** and complementary statistical comparisons between genotypes was done on these raw Q_EPSC_ and Q_Ca_ data. *M* values of fits to normalized and non-normalized data were statistically indistinguishable (*Otof*^WT^: not normalized data vs. normalized data, p = 0.9969; *Otof*^D1060A^ : not normalized vs. normalized data, p = 0.9571; *Otof*^D990-996A^ : normalized data vs. not normalized data, p =0.9972, unpaired t-test), which strengthens the validity of our conclusions regarding the alteration of the Ca^2+^ cooperativity by mutations of the C_2_D domain.

To minimize RRP depletion and rundown, we initially employed 5-ms depolarizing stimuli. However, in 4 of 12 *Otof^10600A^* pairs and 12 of 15 *Otof^D990/996A^* mutant pairs, stimulus duration had to be increased to reliably elicit EPSCs, suggesting impaired release probability in the mutants. In *Otof^WT^* pairs, increasing the stimulus duration from 5 ms to 20 ms did not significantly alter the estimated Ca²⁺ cooperativity values (5 ms: *m* = 4.19 ± 0.49, n = 10; 20 ms: *m* = 4.31 ± 0.52, n = 4; p = 0.7057, unpaired t-test).

Next, we addressed the Ca^2+^ cooperativity of RRP exocytosis in C_2_D mutant IHCs during Zn^2+^ application by membrane capacitance measurements. Within the limits of the method’s sensitivity, the quality of recordings and the achieved sample size we could not observe differences of Ca^2+^ cooperativity of RRP exocytosis between the control and C_2_D mutant mice (**Fig. S7**). This contrasts our preliminary report (*16*) and highlights the importance of paired recordings (**Fig. 3**) for faithful analysis of Ca^2+^ cooperativity of SV release. We further employed 3D electron tomography of C_2_D mutant (*Otof^D1060A^*) IHC synapses to address potential changes of synaptic ultrastructure. Following high-pressure freezing and freeze-substitution, tomograms of 11 synapses of three *Otof^D1060A^* mice were compared to 10 wildtype synapses of 2 mice. Synaptic ultrastructure including the numbers ribbon-associated, membrane-proximal and docked SVs was largely unaltered (**Fig. S8**). We conclude that the *Otof^D1060A^* mutation does not affect synaptic ultrastructure and speculate that this might also be the case for *Otof^D990A^* and *Otof^D990/996A^* mutants. Interestingly, no discernible change in synaptic ultrastructure was found in a C_2_F mutant despite abolished synaptic sound encoding (*16*, *25*).

### Impact of otoferlin Ca²⁺ sensing for fusion on synaptic sound encoding

After demonstrating that Ca^2+^-cooperativity of SV release in IHCs is determined by otoferlin Ca^2+^ binding, we studied the impact of a lower Ca^2+^ cooperativity on synaptic sound encoding. We used both *ex vivo* and *in vivo* recordings from SGNs to evaluate if and how increasing disruption of Ca^2+^ binding to the C_2_D domain in *Otof^D1060A^* and *Otof^D990-996A^* mice affects synaptic transmission at IHC-SGN ribbon synapses beyond Ca^2+^ triggered fusion. In *ex vivo* pre-and postsynaptic paired recordings, as described above, we first analysed Ca^2+^ influx and EPSCs evoked by a 5-ms depolarizing step to −17 mV, delivered before Zn^2+^ application (**Fig S6**). For the analysis of SV release, only trials exhibiting EPSCs—indicating successful synaptic transmission—were included. In order to map synchronous and sustained release and to minimize synaptic failures, we also depolarized IHCs to – 17 mV for 50 ms (**Fig. 4A**). As expected (**Fig. 3** and (*16*)), Ca^2+^ influx was not altered in *Otof^D1060A^* and *Otof^D990-996A^* IHCs (**Fig. 4B, C**). The mean I_Ca,wt_ amounted to - 114 ± 8.59 pA (n = 18) compared to -102 ± 16.9 pA for I_Ca,D1060A_ (n = 11, p >0.05) and -111 ± 8.04 pA for I_Ca,D990-996A_ (n = 20, p >0.05). The mean Q_Ca,wt_ amounted to 5.05 ± 0.35 pC compared to 5.09 ± 0.84 pC for Q_Ca,D1060A_ ( n = 11, p >0.05) and 4.86 ± 0.34 pC for Q_Ca,D990-996A_ (n = 20, p > 0.05).

**Figure 4.**
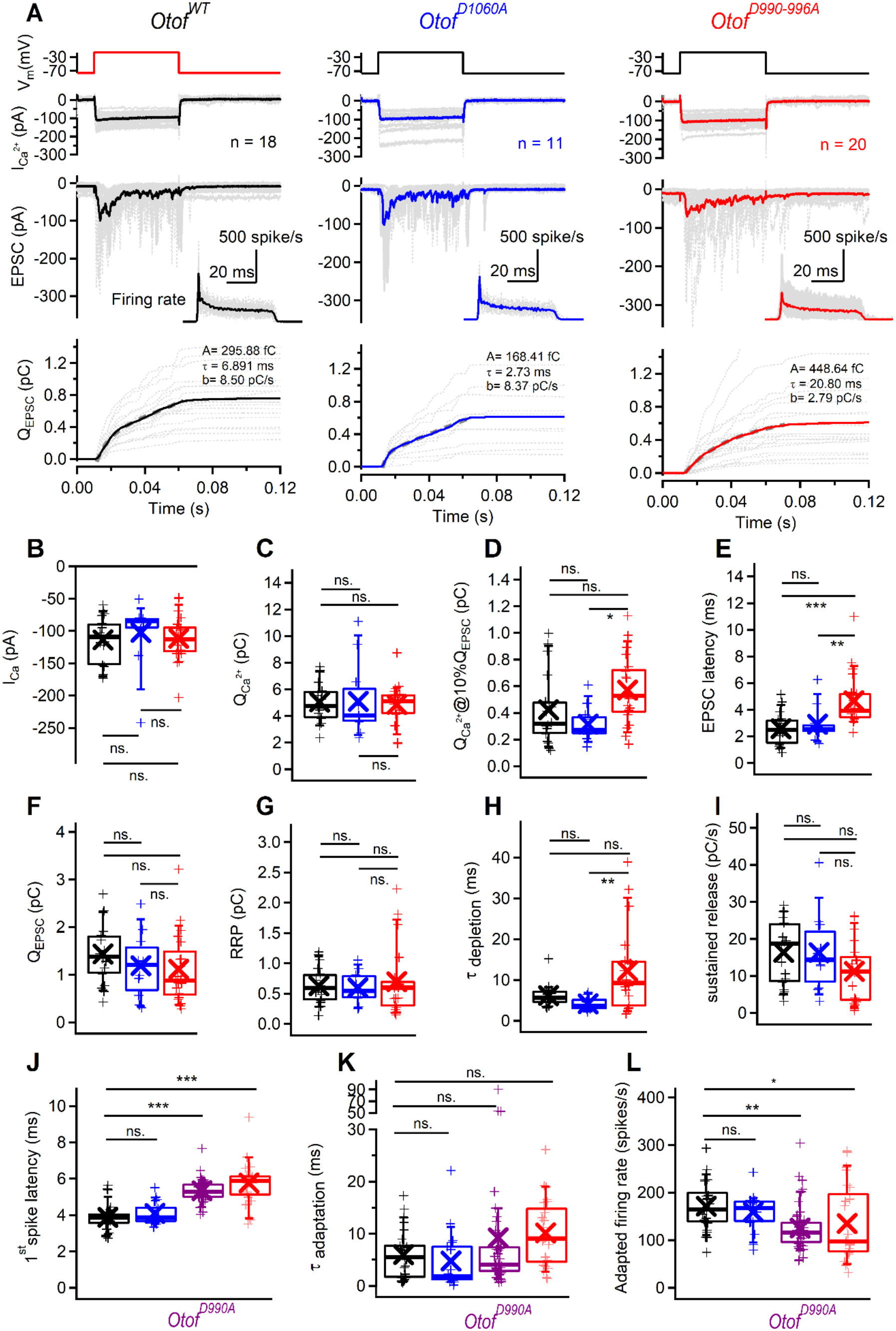
Analysis of synchronous and sustained SV release by *ex vivo* and *in vivo* recordings from *Otof*^WT^, *Otof*^D1060A^ and *Otof*^D990-996A^ synapses. **A.** A 50 ms voltage pulse from -77 mV to -17 mV triggered IHC Ca^2+^ influx (I_Ca_) and concomitant SV release (EPSC). In the top (I_Ca_) and middle panel (EPSC) the solid black, blue and red lines are the average traces of *Otof*^WT^ (n=18), *Otof*^D1060A^ (n=11) and *Otof*^D990-996A^ (n=20) mutants, respectively. Individual traces are displayed on top as thin grey lines. Inserts in the EPSC panel show peristimulus time histograms (PSTH) of *in vivo* SGN firing rates recorded in response to 50 ms tone bursts presented at 5 Hz from *Otof*^WT^ (n= 29, N = 6), *Otof*^D1060A^ (n=17, N=4), and *Otof^D990-996A^* (n=24, N=4) mutants in black, blue, and red, respectively. Solid lines are the average firing rates and responses from individual SGNs are displayed on top as thin grey lines. *These plots include data previously published (*16*). Q_EPSC_ traces were generated by the integration of the EPSC traces. Solid black, blue and red lines are the average traces and individual traces are displayed on top as thin grey lines. Dashed lines on top of the Q_EPSC_ traces indicate fits by the sum of exponential and line functions. **B-I**. Box plots of synaptic release parameters *Otof*^WT^, *Otof*^D1060A^ and *Otof*^D990-996A^ IHCs. **B.** I_Ca_: Ca^2+^ current. **C.** Q_Ca_: charge of I_Ca_ traces. **D.** Q_Ca_@10%Q_EPSC_: was measured at the time point when 10% of maximal Q_EPSC_ was reached. **E.** EPSC latency is defined as the time interval between the onset of the depolarizing step and the first occurrence of 10% of the peak amplitude of EPSC. F. Q_EPSC_: charge of EPSC traces. G. RRP: Readily releasable pool, it was estimated as the “A” parameter of the exponential fit function. H. We considered τ depletion as the time constant of the exponential function. I. Sustained release was estimated with the following line function (b). **J-M**. Box plots of *in vivo* SGN firing parameters derived from the PSTHs shown in A with the addition of data from *Otof*^D990A^ mutants shown in magenta (n=45, N=6). **J**. Median first spike latency. **K**. Time constant of the single exponential function fit to the adaptation of the SGN firing response from the onset firing to the adapted firing rate. **L**. Adapted firing rate defined as the average SGN firing rate from 35 to 45 ms in the PSTH. *PSTH plots in A and boxplots J-L contain previously published data (*16*). Namely, all *Otof*^WT^ data, 8 *Otof*^D1060A^ units, 23 *Otof*^D990A^ units, and 19 *Otof*^D990-996A^ were previously published; the rest are newly recorded. Statistical significance is indicated as follows: ns. not significant; * p < 0.05; ** p < 0.01; *** p < 0.001.

Given the stochastic nature of SGN EPSCs, we focused our analysis on Q_EPSC._ To assess the Ca^2+^ sensitivity of SV fusion we quantified Q_Ca_ required to elicit 10% of the maximal Q_EPSC._ We observed a trend toward increased Q_Ca_ requirement in *Otof^D990-996A^* synapses compared to *Otof^WT^* and *Otof^D1060A^* suggesting a reduced Ca^2+^ sensitivity of SV fusion although this difference did not reach statistical significance **(Fig. 4D**, mean Q_Ca@10%EPSC,WT_: 0.42 ± 0.06 pC, n = 18; Q_Ca@10%EPSC,D1060A_: 0.31 ± 0.40 pC, p > 0.05, n = 11; Q_Ca@10%EPSC,D990-996A_: 0.57 ± 0.06 pC, p > 0.05, n =20). Next, we measured the time of the first detectable rise in EPSCs of otoferlin C_2_D mutants and identified a significant increase in EPSC latency in *Otof^D990-996A^* synapses compared with wild-type or *Otof^D1060A^* synapses (**Fig. 4E**, mean EPSC_latency,WT_: 2.58 ± 0.28 ms, n =18; EPSC_latency,D1060A_: 2.91 ± 0.40 ms, n = 11, p > 0.05; EPSC_latency,D990-996A_: 4.67 ± 0.45ms, n = 20, p < 0.001) suggesting slowed SV release kinetics. On the other hand, total glutamate release during the depolarization was not significantly altered as indicated by statistically indistinguishable Q_EPSCs_ recorded from *Otof^D1060A^* and *Otof^D990-996A^* SGNs compared to *Otof*^WT^ (**Fig. 4F**, mean Q_EPSC,WT:_ 1.43 ± 0.15 pC, n = 18; Q_EPSC,D1060A:_ 1.18 ± 0.20 pC, n = 11, p > 0.05; Q_EPSC,D990-996A:_ 1.11 ± 0.16 pC, n = 20, p > 0.05).

We then fitted the sum of single exponential and line functions (dashed lines in **Fig. 4A**) to Q_EPSC_ over the course of the depolarization. The rationale for this fit function is that RRP release is reflected in an exponential function while the line portion reports sustained exocytosis. In agreement with the unaltered Q_EPSC_ size at the end of the stimulus, the RRP size - approximated from the amplitude of the exponential Q_EPSC_ component - was not significantly changed in *Otof^D1060A^* and *Otof^D990-996A^* synapses (**Fig. 4G**, mean RRP_WT_: 0.63 ± 0.07 pC, n = 18; RRP_D1060A_: 0.60 ± 0.08 pC, n = 11, p > 0.05; RRP_D990-996A_: 0.69 ± 1.28 pC, n = 20, p > 0.05). This agrees with the unaltered number of membrane-proximal SVs in *Otof^D1060A^* IHC observed in EM (Supplementary **Fig. S7**). The time constant of the exponential component (t_depletion_) was longer for *Otof^D990-996A^* synapses but did not change significantly for *Otof^D1060A^* synapses (**Fig. 4H**, τ_depletion,WT_: 6.17 ± 0.64 ms, n = 18; τ_depletion,D1060A_: 4.14 ± 0.53ms, n = 11, p > 0.05; τ_depletion,D990-996A_: 12.22 ± 2.32 ms, n = 20, p < 0.01). Longer latency and slower depletion indicate a lower release probability of *Otof^D990-996A^* synapses. To further interrogate potential differences in SV pool dynamics, we also fitted the Q_EPSC_ traces by the sum of double exponential functions and line. Notably, 4 out of 18 wild-type Q_EPSC_ traces were best fitted by a double-exponential rather than a single exponential, whereas all of the Q_EPSC_ traces of otoferlin mutant synapses were best approximated with a single exponential. Therefore, for the comparison of RRP size and release kinetics across genotypes, we refer to the results obtained with single exponential plus linear function for all datasets. The two kinetic components of RRP release observed for some wild-type synapses are reminiscent of findings in other neurosecretory preparations with RRP subpools (*55*–*57*). Lastly, sustained SV release – approximated by the slope of the Q_EPSC_ line fit beyond RRP depletion - was not statistically distinguishable among otoferlin C_2_D mutants (**Fig. 4I**, mean sustained-release,_WT_: 16.3 ± 2.05 pC/s, n = 18; sustained-release,_D1060A_: 16.2 ± 3.17 pC/s, n = 11, p > 0.05; sustained-release,_D990-996A_: 11.2 ± 1.82 pC/s, n = 20, p > 0.05). However, *Otof^D990-996A^* synapses exhibited a trend toward reduced sustained SV release. As sustained release reflects rapid SV replenishment and subsequent fusion, this could reflect the impact of reduced release probability and/or mild impairment of SV replenishment during maximal stimulation. To estimate SV release rate, the initial rising phase of the Q_EPSC_ trace was fitted with a linear function over the time window from 0 to 10 ms following stimulation. The initial SV release rate was defined as the slope of the fitted line (*b*), representing the rate of charge transfer per unit time during the initial phase of neurotransmitter release. The average initial SV release rate was 5.19 ± 6.99 pA(n = 18) for *Otof^WT^*. The initial release rate was not significantly different from that of the *Otof^D1060A^* mutant (4.51 ± 7.96 pA, n = 11; p > 0.05, unpaired two-sample t-test) or the *Otof^D990–996A^* mutant (3.82 ± 6.06 pA, n = 20; p > 0.05, unpaired two-sample t-test). Furthermore, no significant difference was observed between the two mutant variants (*Otof^D1060A^* vs. *Otof^D990–996A^*; p > 0.05, unpaired two-sample t-test). The observed trend toward initial reduced release rate in the *Otof^D990–996A^* mutant compared to *Otof^WT^* correlates with the diminished onset firing rate recorded in vivo suggesting a functional link between impaired SV release kinetics and spike generation in auditory neurons (*53*, *58*, *59*).

To interrogate IHC-SGN transmission *in vivo*, we performed juxtacellular recordings from individual SGNs in *Otof*^WT^, *Otof*^D1060A^, *Otof*^D990A^, and *Otof*^D990-996A^ mutant mice. We previously published a general characterization of the SGN firing properties in these mutants (*16*), and here present an extended dataset with the addition of a specific protocol for evaluating SV replenishment, described below. Since the vast majority of SGNs receive input from a single IHC (*60*), SGN firing rate reports SV release from individual IHC active zones, in combination with neuron refractoriness (*58*, *61*). Findings from the *in vivo* recordings of SGN in the *Otof* mutant mice reflect the key conclusions about IHC release dynamics obtained from the *ex vivo* recordings, including slowed SV release kinetics and lower release probability. First spike latency was longer (**Fig. 4J**; **Table S3** (*16*)) and more varied (**Table S3**; (*16*)) in *Otof^D990A^* and *Otof^D990-996A^* SGNs consistent with the longer synaptic delay found in *Otof^D990-996A^* in *ex vivo* paired recordings. Together with the reduced onset firing rates observed (**Table S3**; (*16*)), these findings indicate impaired encoding of sound onset in *Otof*^D990A^ and *Otof*^D990-996A^ mutants. The reduction in SGN onset firing rate *in vivo* is likely more drastic than this observed reduction in SV release rate due to the impairment in firing synchronicity across different repetitions, as shown in the increased variance of the first spike latency (**Table S3**). Single exponential fitting of the spike rate adaptation from onset to sustained firing showed a longer time constant in *Otof^D990A^* and *Otof^D990-996A^* SGNs (**Fig. 4K**, for *Otof*^D990-996A^ also (*16*)), indicating slowed spike rate adaptation. This reflects the slowed RRP depletion kinetics observed with exponential fitting of the Q_EPSC_ *ex vivo*. In comparison to the strong reduction in onset firing, adapted firing of SGNs in *Otof*^D990A^ and *Otof*^D990-996A^ was less impaired (**Fig. 4L**, **Table S3** (*16*), mirroring the trend towards reduced sustained SV release in *Otof*^D990-996A^ ex vivo. This led us to hypothesize that a deficit in SV replenishment, if any, would be mild.

In order to directly scrutinize a potential deficit in SV replenishment after RRP depletion, we applied a paired-pulse protocol *ex vivo* and a paired-tone burst (forward masking) paradigm *in vivo* ((*53*, *62*) and below). The rationale is to deplete the RRP with the first stimulus (masker) and test for RRP recovery from depletion with the second stimulus (probe) at different interstimulus interval. In pre- and postsynaptic recordings *ex vivo*, we employed a 100 ms depolarization for RRP depletion (masker: −17 mV from a holding potential of −70 mV), followed by a 10 ms depolarization (−17 mV, 64 ms latency) as a probe for RRP recovery (**Fig. 5A** (*53*)). The ratio of the Q_EPSC_ of the probe response (Q_EPSC probe_, measured over 15 ms) to that of the masker Q_EPSC_ (Q_EPSC masker_, measured over 15 ms) was not significantly different between *Otof^D990-996A^* and *Otof*^WT^ synapses (**Fig. 5B**). This suggests that SV replenishment of *Otof^D990-996A^* synapses was unaltered under these conditions.

**Figure 5.**
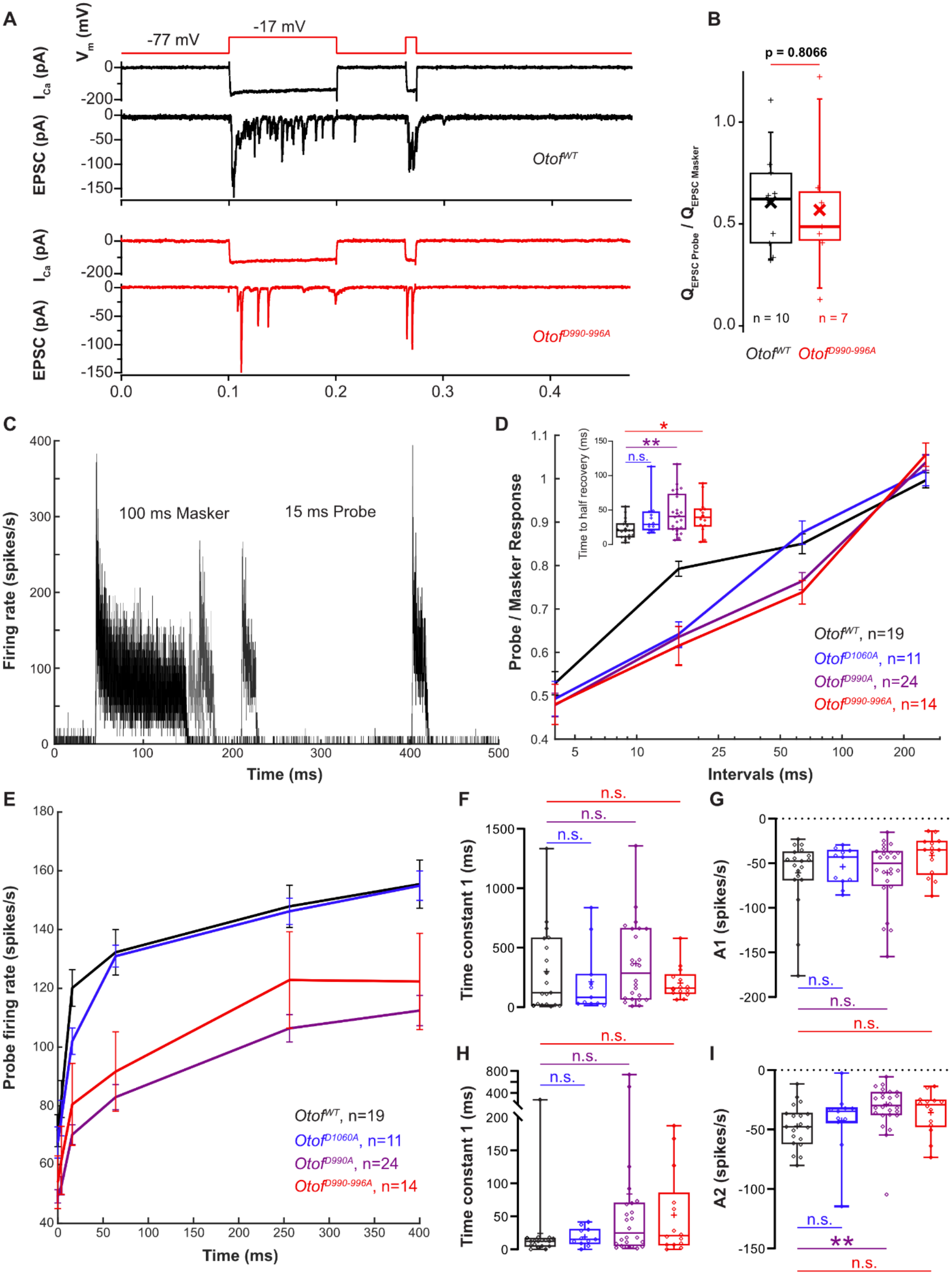
Disrupting Ca^2+^ binding to the C_2_D domain subtly impairs SV replenishment *in vivo* but not *ex vivo* as exhibited with complementary forward masking stimulation protocols. **A.** Representative I_Ca_ andEPSCs responses to forward masking stimulation protocol in Otof^WT^ and Otof ^D990-996A^ IHC – SGN pairs recorded ex vivo. The two stimulus (top panel) consists of two sequential voltage steps to -17 mV (“masker” – 100 ms and “probe” – 10 ms) separated by 64 ms interstimulus intervals. **B.** Recovery from RRP depletion shown as ratio of Q_EPSC_ probe and Q_EPSC_ masker. The size of Q_EPSCs_ were measured at the time point 15 ms after stimulation. **C.** Example traces of single SGN firing responses to the *in vivo* forward masking protocol, which consists of a 100 ms masker stimulus followed by a 15 ms probe stimulus presented at intervals of 4 ms, 16 ms, 64 ms or 256 ms after the end of the masker. The protocol is repeated at a rate of 2Hz for 24 repetitions per interstimulus interval. Both masker and probe are tone bursts at the characteristic frequency and 30 dB SPL above threshold of the specific SGN. **D.** Recovery of the probe firing rate relative to the onset masker firing rate (first 10ms of masker stimulus) in *Otof*^WT^ (black, n= 19, N=5), *Otof*^D1060^A (blue, n=11, N=3), *Otof*^D990A^ (purple, n=24, N=5), and *Otof*^D990-996A^ (red, n=14, N=4) mutants. The lines represent the average recovery ± SEM. The boxplot in the small panel insert shows the time to half recovery of the probe response, where the masker onset response is defined as the fully recovered response at t = 400ms. **E-I:** Double exponential fitting of the probe response recovery. **E**. Probe firing rate with t = 0 defined as the adapted firing rate to the masker (85-95ms) and t=400ms defined as the masker onset response (0ms-10ms) in the 4 ms interstimulus interval condition. The lines represent the average probe firing ± SEM. This response was fitted with a double exponential function and the resulting coefficients are shown in the boxplots: **F.** Time constant 1 (τ_slow_), **G.** A1 (A_slow_), **H.** Time constant 2 (τ_fast_), and **I.** A2 (A_fast_). Data in D (small panel) and F-I are shown as box and whisker plots displaying median, mean (+), 25th and 75th percentiles (box), and minimum and maximum percentiles (whiskers) with individual data points overlaid as diamonds.

Next, we probed the RRP recovery *in vivo* by examining the recovery of sound-onset firing in SGNs. We employed a strong 100 ms masker tone burst (30 dB (SPL) above threshold) at the characteristic frequency of the SGN, thus driving the SGN into spike rate adaptation (*62*, *63*). Then, a 15 ms probe stimulus of identical intensity was presented at various interstimulus intervals to characterize RRP recovery from depletion in silence (**Fig. 5C**). The time to half recovery was twofold longer in *Otof^D990A^* and *Otof^D990/996A^* SGNs as compared to *Otof*^WT^, while a similar trend in *Otof^D1060A^* SGNs did not reach statistical significance (**Fig. 5D**). This suggests that abolishing Ca^2+^ binding to the C_2_D domain might subtly impair SV replenishment *in vivo*, albeit to a lesser extent than seen in C_2_C mutants (fivefold, (*6*)). We then further scrutinized SV replenishment through double exponential fitting of the recovered onset firing rate (**Fig. 5E-I**). Both fast and slow components of recovery were largely unaffected across all three mutant strains, except for a reduced amplitude of the fast component in *Otof^D990A^* (**Fig. 5I**), likely accounting for much of the slowed recovery in this strain (**Fig. 5D**).

Overall, the *ex* and *in vivo* analysis of RRP recovery supports the hypothesis disrupted Ca^2+^ binding to the C_2_D domain does slightly but not substantially diminish SV replenishment which cannot fully account for the decreased onset firing. This supports our conclusion of a reduced release probability.

## Discussion

Sound encoding requires highly synchronous SV release and rapid SV replenishment to the RRP. Otoferlin is indispensable for both, but its involvement at multiple stages of the SV cycle has complicated the assignment of a specific role as the Ca^2+^ sensor of fusion. Recent work provided a structural framework for otoferlin-mediated membrane engagement and initial evidence for an altered Ca^2+^ dependence of exocytosis upon mutating the C_2_D domain (*16*). Here, we advanced our understanding of otoferlin structure and function by addressing i) whether the characteristic membrane-bound architecture is retained in full-length human otoferlin and ii) how Ca^2+^ binding to otoferlin contributes to the steep Ca^2+^ dependence of release at individual IHC synapses. The human structure identifies a composite C_2_G–juxtamembrane (JM) membrane-binding module, whereas the single-synapse physiology links progressive impairment of C_2_D Ca^2+^ binding to a graded reduction in the Ca^2+^ cooperativity of release. Complementary *ex vivo* and *in vivo* single synapse physiology distinguishes impaired fusion from a major deficit in SV replenishment. These findings connect molecular Ca^2+^ sensing to the temporal precision of synaptic sound encoding.

### Architecture of membrane-bound human otoferlin

The cryo-EM structure of membrane-bound full-length (1-1997) human otoferlin (∼2.63 Å) substantiates the overall ring-like architecture described for the soluble mouse construct (residues 216–1931) (*16*). Despite use of the full-length protein and PI(4,5)P₂-free nanodiscs, the principal lipid contacts involve C_2_B and the C-terminal C_2_F–C_2_G region. The asymmetric membrane engagement of otoferlin therefore appears to be an intrinsic property of its closed conformation rather than a peculiarity of the truncated construct or a requirement for PI(4,5)P₂. This contrasts with the more extended membrane interfaces described for other ferlins (*34*). In particular, the Ca^2+^-binding C_2_C and C_2_D domains remain disengaged from the bilayer in this state, arguing that Ca^2+^ binding and direct membrane insertion need not be obligatory concomitants for every Ca^2+^-binding domain of otoferlin. The human structure reveals how the previously omitted JM region contributes to lipid engagement (**Fig. 1**). The resolved JM segment (residues 1916–1948) folds onto the convex surface of C_2_G, forming an extensive interface with the domain, including contacts with its L2 loop. The hydrophobic C-terminal residues of the resolved segment insert into the lipid bilayer adjacent to the Ca^2+^-binding loops of C_2_G. Together with the Ca^2+^-sensitive phospholipid-binding pocket shared by C_2_F and the C_2_G β-hairpin, this creates a multipartite C-terminal membrane-binding module that couples Ca^2+^ coordination, phospholipid recognition and membrane insertion. The displacement of C_2_G relative to the mouse structure is consistent with stabilization of its membrane pose by the JM region. Moreover, folding of the JM region is predicted to bring the transmembrane anchor closer to the cytosolic ring. Such a rearrangement could contribute to tight apposition of membranes during docking and fusion, although the topology and dynamics of this process remain to be established.

The experimental human structure also provides a more direct framework for interpreting disease-associated *OTOF* variants (**Fig. 2 and Table S2**). In particular, the JM region, not accessible in the previous structure, now offers a structural context for substitutions such as A1927V and R1939Q. The clustering of curated missense substitutions in the C_2_F–C_2_G–JM region (22 of 34) highlights the clinical relevance of this membrane-engaging module. For example, D1842N affects a Ca^2+^-coordinating residue in the L3 loop of C_2_G, predicting compromised Ca^2+^ binding. This interpretation is consistent with the severe exocytosis and hearing phenotype of mice carrying substitutions of C_2_G Ca^2+^-coordinating residues despite substantial residual otoferlin (*44*). In contrast, the C_2_F substitution I1573T has been associated with strongly reduced otoferlin abundance and impaired exocytosis in mice (*25*). These examples illustrate how loss of protein stability and disruption of a functional binding site may converge on auditory synaptopathy through different routes. This distinction is relevant to otoferlin replacement therapy. Overall, our structure-guided analysis of human otoferlin patient variants reveals multiple potential disease mechanisms, ranging from compromised domain folding and altered tertiary domain interfaces to direct interference with Ca²⁺ coordination and lipid-binding properties. Our high-resolution cryo-EM structure of full-length human otoferlin in the active conformation, therefore, provides an important structural reference for future disease modelling and functional characterization in cellular and animal models.

### Otoferlin provides the molecular basis of Ca²⁺ cooperativity of SV fusion in IHCs

A stringent test of a candidate Ca^2+^ sensor is whether targeted changes to its Ca^2+^-binding sites alter the Ca^2+^ dependence of release itself, rather than merely reducing the amount of release. C_2_D offers an informative perturbation: it coordinates two Ca^2+^ ions but does not directly engage the lipid nanodisc in the resolved closed conformation, and its mutations are less disruptive to overall synaptic function than mutations of the membrane-engaging C-terminal domains (*16*). In our earlier work, membrane capacitance recordings from *Otof*^D990A^ IHCs suggested a loss of Ca^2+^ cooperativity, but the low apparent cooperativity even in controls (m ≈ 2), limited sensitivity for brief stimuli and summation across heterogeneous active zones precluded a quantitative assignment (*16*). Moreover, otoferlin abundance was reduced in *Otof*^D990A^ IHCs, unlike in the *Otof*^D1060A^ and *Otof*^D990/996A^ lines used for the present paired recordings. The inability of our complementary capacitance measurements to resolve genotype-dependent differences (**Fig. S7**) further illustrates the limitations of that readout for this particular question.

By measuring glutamate release at an individual active zone while titrating Ca^2+^ influx at maximal channel activation, paired IHC–SGN recordings overcome the problem of averaging release across the cell and provide sufficient sensitivity to analyse the Ca^2+^ dependence of initial release without confounding RRP depletion and SV replenishment. The resulting apparent Ca^2+^ cooperativity of wild-type synapses (m = 4.23 ± 0.11) is in excellent agreement with previous single-synapse measurements (*47*) and the high cooperativity inferred from Ca^2+^ uncaging (*26*). Substitutions predicted to disrupt one (D1060A) or both (D990/996A) C_2_D Ca^2+^-binding sites shifted *m* to 3.42 ± 0.20 and 2.98 ± 0.22, respectively (**Fig. 3**). Both mutants differed significantly from wild type, although the difference between the two mutant groups did not reach statistical significance. In conjunction with preserved whole-cell Ca^2+^ influx, previously reported largely normal otoferlin levels and the absence of a major replenishment or readily releasable pool (RRP) deficit, these graded changes implicate otoferlin directly in binding of several Ca^2+^ ions for triggering fusion. The power of the initial SV release-Ca^2+^ influx function is an apparent measure of the intrinsic Ca^2+^ dependence, not a literal count of Ca^2+^ ions bound at the instant of fusion. Accordingly, the smaller-than-integer shifts are compatible with a multistep, multidomain sensing mechanism. Our data do not establish which of the remaining Ca^2+^-binding sites participate in the final triggering reaction. Nonetheless, the quantitative relationship between the number of targeted sites and the Ca^2+^ dependence of release provides, to our knowledge, the strongest functional support to date for otoferlin as the Ca^2+^ sensor of SV fusion in IHCs. A previous study disrupted C_2_C Ca^2+^ binding (*Otof*^D515/517A^, (*15*)) and combined C_m_ recordings from IHCs with slow Ca^2+^ uncaging to assess the role of C_2_C in exocytosis. Using Hill function fitting, the study revealed a very high affinity for exocytosis in wild-type IHCs (EC_50_ ∼2.5 µM) which was reduced in *Otof*^D515/517A^ IHCs (∼10 µM, **Fig. 6**), while the cooperativity assessed as the Hill coefficient was not altered (∼3.2). The estimated high Ca^2+^ sensitivity contrasts previous work that required [Ca^2+^] ≥ 10 µM for significant exocytic C_m_ to occur (*26*) and is also an order of magnitude higher than that described for synaptotagmin 1 (*64*).

**Figure 6.**
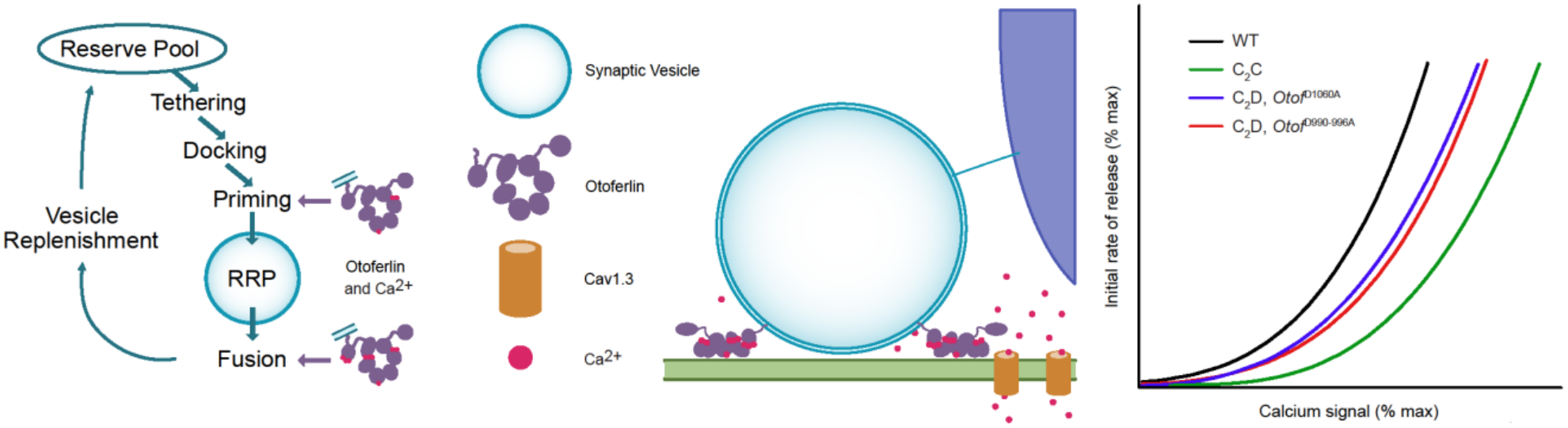
Ca^2+^ sensing for fusion is a key role of otoferlin. (Left) Otoferlin has been implicated in several steps of the SV cycle of IHCs: Ca^2+^ sensing for SV fusion (the present MS and ref. (*5*, *15*, *16*, *21*), replenishment of readily releasable pool (RRP)(*6*, *12*–*14*) and exocytosis-endocytosis coupling (*17*–*19*, *24*, *71*). (Middle) Ca^2+^ binding to otoferlin likely triggers SNARE (not displayed)-dependent fusion or even initiates direct otoferlin-mediated fusion. (Right) supralinear apparent Ca^2+^ dependence of SV release in wild-type (WT) IHCs and IHCs of mice with altered Ca^2+^ binding to the C_2_C (green, (*15*)) and the C_2_D domain (blue and red, this MS). Exocytosis of C_2_C mutant IHC showed decreased Ca^2+^ affinity (right shift), the Ca^2+^ cooperativity (assessed as Hill coefficient) was not changed. SV release of C_2_D mutant IHCs showed a reduced Ca^2+^ cooperativity, indicating a role of otoferlin in Ca^2+^ sensing for SV release.

The calyx of Held, a fast synaptic relay in the auditory brainstem, has a similarly high intrinsic Ca^2+^ cooperativity (*m ∼5,* (*65*). It employs synaptotagmin-2 with two C_2_ domains and five Ca^2+^-binding sites (*66*). Synaptotagmin-2 deletion reduced cooperativity (*m* ∼ 2, (*66*) and the C_2_B D364N substitution abolished highly cooperative synchronous release while preserving clamping of residual, near-linear release (*m* ∼ 1; (*67*)). In hippocampal neurons that use synaptotagmin-1, a R233Q substitution in C_2_A left cooperativity unchanged for Syt1 (1.7→1.6; (*68*) which was also found for D229E in Drosophila synaptotagmin-1 at the neuromuscular junction (2.69→2.52; (*69*)), despite reduced apparent Ca²⁺ affinity in both cases. Conversely, affinity-enhancing tryptophan substitutions in both synaptotagmin-1 C_2_ domains reduced cooperativity (2.5→1.6; (*70*)), suggesting that changes in apparent Ca²⁺ affinity and release cooperativity are not obligatorily coupled.

### Ca²⁺ binding to otoferlin shapes temporally precise synaptic sound encoding

The paired recordings also provide a mechanistic explanation for the impaired sound-onset coding previously observed in C_2_D mutants (*16*). In *Otof*^D990/996A^ synapses, the prolonged EPSC latency, tendency toward slower RRP depletion and trend toward a higher Ca^2+^ charge requirement for release point to impaired effective Ca^2+^ sensitivity and a lower initial release probability. The largely preserved estimated RRP size and cumulative release argue against a major loss of fusion-competent vesicles. Consistent with this interpretation, the extended *in vivo* dataset shows delayed and less synchronized onset firing and slower spike-rate adaptation in the *Otof*^D990A^ and *Otof*^D990/996A^ mutants (**Fig. 4**). Thus, altered molecular Ca^2+^ sensing disproportionately affects sound-onset coding. The preserved synaptic ultrastructure in *Otof*^D1060A^ mice (**Fig. S8**) is consistent with a functional rather than gross structural perturbation.

Why employ a Ca^2+^ sensor with multiple binding sites for synaptic vesicle (SV) release in sound encoding? The relatively low Ca^2+^ affinity of the release machinery in mature IHCs, inferred from the Ca^2+^ dependence of fast exocytosis using a five-step kinetic model (first-step K_D_ ≈ 78 µM, (*26*)) is comparable to that of the release machinery at the calyx of Held synapse. The calyx of Held shows similar low Ca^2+^ affinity (first-step K_D_: ∼80 µM for the immature (*65*) and ∼120 µM for mature calyx (*72*)). Both synapses transmit sound information with utmost temporal precision as required e.g. for binaural sound source localization (*73*, *74*). Mature calyxes of Held (*72*, *75*) and IHC synapses of hearing mice (*27*, *29*, *31*, *47*) exhibit tight, nanodomain-like Ca^2+^ control of exocytosis (**Fig. 6**, (*73*)). At IHC synapses, the estimated effective coupling distance between Ca^2+^ channels and the release sensor is approximately 17 nm (*31*, *76*), consistent with the nanocluster-based organization of presynaptic Ca^2+^ channels (*76*). Such tight coupling can expose the release sensor to high local [Ca^2+^] during channel openings, potentially approaching saturation of the fast release machinery (*26*, *72*, *76*). [Ca^2+^] in nanodomains exceed the microdomain [Ca^2+^] at hair cell AZs (*31*, *77*) estimated to be ∼40 µM for IHC AZs (*54*). By promoting rapid Ca^2+^ binding and reducing the dependence of fusion kinetics on local [Ca^2+^], nanodomain control may limit the latency and jitter of SV release. Release timing would then be closely linked to Ca_V_1.3 channel gating, potentially helping preserve the temporal precision of sound encoding over a range of sound intensities ((*47*, *73*), **Fig. 6**). Strong endogenous Ca^2+^ buffering (*31*, *77*), tight channel–sensor coupling and the relatively low Ca^2+^ affinity of the release machinery may together promote functional independence of individual IHC active zones (AZs) by limiting the influence of Ca^2+^ from neighboring AZs or other sources, such as mechanoelectrical transduction. Such compartmentalization could help IHCs distribute sound-intensity information among afferent synapses through differences in the voltage dependence of Ca_V_1.3 channel activation and other synaptic properties across AZs (review in: *1*, refs. *51*–*53*, *78*, *79*).

### C₂D Ca²⁺ binding is more critical for fusion than for SV replenishment

Sustained exocytosis and adapted SGN firing reflect both SV fusion and replenishment, making it difficult to distinguish their contributions to impaired release. Whereas the earlier characterization of the C_2_D mutants favored a fusion deficit (*16*), it did not directly test RRP recovery. Here, to our knowledge for the first time, we applied complementary single-synapse forward-masking paradigms *ex vivo* and *in vivo* and used this for a comprehensive analysis of otoferlin mutants (**Fig. 5**). In *ex vivo* paired recordings, recovery of the glutamate response after a depleting depolarization was not significantly different between *Otof*^D990/996A^ and wild-type synapses. *In vivo*, the time to half-recovery of sound-onset firing was approximately doubled in *Otof*^D990^ and *Otof*^D990/996A^ SGNs, while the fast and slow recovery time constants were largely preserved and the amplitude of the fast component was reduced in D990A. The two readouts converge on the conclusion that RRP recovery is largely preserved, with a modest impairment in vivo that is insufficient to account for the pronounced onset-coding deficits. The *ex vivo* assay isolates synaptic transmission from spike generation, whereas acoustic forward masking tests recovery in the intact auditory periphery. These results contrast with the more pronounced replenishment defect reported upon disruption of Ca^2+^ binding to C_2_C (*15*), and with the marked auditory fatigue of the I515T (*6*) and Pachanga (*12*) mutants. This comparison supports a functional specialization of otoferlin’s Ca^2+^-binding domains: C_2_D Ca^2+^ binding appears to contribute preferentially to the triggering of fusion, whereas C_2_C Ca^2+^ binding is also important for efficient replenishment. The architecture of otoferlin may thus support distinct Ca^2+^-dependent transitions during the SV cycle, with partly separable requirements for replenishment and fusion. Together, the full-length human structure and the quantitative analysis of release and recovery at single synapses identify how a multi-C_2_-domain protein can support both the speed and the endurance of auditory neurotransmission.

### Limitations of the study

The structure was determined using full-length human otoferlin in a Ca^2+^-bound, anionic nanodisc-associated state. Although the JM region was resolved, the flexible N-terminal C_2_A domain and the transmembrane helix could not be modeled unambiguously. Thus, the position of the transmembrane anchor and the predicted shortening of the JM linker are not directly resolved structural observations. The single membrane-bound conformation also does not reveal the sequence of Ca^2+^-dependent transitions, the cis versus trans topology of lipid engagement between the SV and active-zone membranes, or the contribution of other fusion-machinery components. C_2_A has been structurally characterized in isolation (*80*) and lacks detectable Ca^2+^- and lipid-binding activity (*21*, *81*), but its position remains uncertain. Moreover, biophysical studies of Ca^2+^ binding by purified wild-type and mutant otoferlin beyond published work on isolated C_2_ domains and fragments (*5*, *12*, *21*, *80*, *82*) remain an important task for future studies. The structural effects assigned to patient variants are predictions based on the wild-type structure, not direct measurements of the structures, stability or Ca^2+^-binding properties of the individual mutant proteins.

Paired recordings resolve release at a single IHC–SGN synapse, but the whole-cell Ca^2+^ current or charge serves as a proxy for the local fusogenic Ca^2+^ signal. The rapidly flickering Zn²⁺ block is expected to scale the temporally filtered Ca^2+^ signal, but neither local Ca^2+^ concentrations nor channel–release-site coupling were measured directly. The fitted exponent therefore reports apparent Ca^2+^ cooperativity rather than microscopic binding stoichiometry or affinity. The need for longer stimuli in some mutant recordings and the use of EPSC charge may introduce residual effects of RRP depletion, replenishment or postsynaptic receptor nonlinearities. Stimulus duration did not alter the exponent in wild type, but such effects in mutants cannot be excluded. Moreover, the difference between the two mutant exponents was not statistically significant; larger samples and direct measurements of Ca^2+^ binding by the mutant proteins will be required to resolve the contribution of individual sites. Potential allosteric effects of the substitutions or changes in Ca^2+^-channel coupling cannot be excluded. The paired recordings addressed D1060A and D990/996A, not D990A, and ultrastructural analysis was restricted to D1060A; conclusions should not be generalized to all three alleles without further study.

The recovery protocols provide complementary functional estimates of RRP refilling, but neither counts refilled vesicles independently of fusion. Recovery of the probe EPSC also depends on the efficacy of release during the masker and probe, and recovery of SGN firing is additionally shaped by neural refractoriness and other peripheral adaptation processes. *Ex vivo* recovery was examined for D990/996A and wild type, whereas in vivo recovery covered all three mutants; age and stimulation differed between preparations. Moreover, isoflurane anesthesia may reduce spontaneous firing (*83*), limiting interpretation of absolute activity *in vivo*. Thus, our results argue against a major replenishment deficit under the tested conditions but do not rule out more subtle or activity-dependent deficits.

Finally, the molecular mechanism coupling Ca^2+^ occupancy of C_2_D to the membrane-engaging modules and ultimately to fusion, as well as the stoichiometry and protein composition of the fusion complex, remain to be determined.

## Materials and Methods

### Animals

The generation of *Otof* mutant mice using CRISPR/Cas9 and their preliminary characterization is described in (*16*). Mice of either sex, aged between 2 and 52 weeks, were used for experiments. Mice were group-housed with up to five mice per ventilated cage, provided with environmental enrichment (cardboard rolls and wood wool), fed an ad libitum diet of standard chow, and kept on a 12/12hr light/dark cycle. Mice were housed in the animal facility of the Max Planck Institute for Multidisciplinary Sciences or in the Central Animal Facility of the University Medical Center Göttingen. All experiments complied with national animal care guidelines and were approved by the University of Göttingen Board for Animal Welfare and the Animal Welfare Office of the State of Lower Saxony (AZ19/3133, AZ19/3134, and AZ24/0656).

### Purification of human and mouse otoferlin and cryo-EM sample preparation

Codon-optimized human otoferlin (canonical isoform, Q9HC10, residues 1-1997) was synthesized by GenScript and cloned into the pFastbac-Dual vector backbone for insect cell expression. The human otoferlin construct was cloned in-frame with an N-terminal twin-StrepII affinity tag, which can be cleaved with the HRV-3C (Human Rhinovirus 3C) protease (*84*), using the BamHI/HindIII restriction sites. The D990A/D996A/D1060A substitutions in the C_2_D domain of mouse otoferlin (residues 216-1931) (*16*, *84*), targeting the Ca^2+^-binding sites, were introduced by sequential “around-the-horn” PCR-based site-directed mutagenesis using the following 5’-phosphorylated primers: 5’-CTGTCAGCCCCCTTCGCC-3’ (D990A/D996A forward), 5’-CTGTCAGCCCCCTTCGCC-3’ (D990A/D996A reverse), 5’-AAGGCCGCCTTCATGGGA-3’ (D1060A forward), and 5’-GCCCATAGAGTCTTGGTC-3’ (D1060A reverse). Cloning primers were synthesized by Microsynth Seqlab GmbH (Göttingen) and all otoferlin constructs were verified by Sanger sequencing (Microsynth Seqlab GmbH, Göttingen).

Sf9 insect cell cultures (*Spodoptera frugiperda*) were maintained in ESF 921 medium (Expression Systems) and recombinant baculoviruses carrying otoferlin genes were prepared as described previously (*84*–*86*). For large-scale expression of human and mouse otoferlin variants, Sf9 cultures were grown at a density of ∼1.0x10^6^ cells/mL and infected with the prepared V1 baculoviruses at ratios of ∼1:150-1:250, depending on the otoferlin construct. Baculovirus-infected cells were harvested after 72 hours, washed with A150 buffer (25 mM HEPES-KOH, pH 7.5-7.7, 150 mM KCl), and stored as cell pellets at -80°C.

Wild-type and D990A/D996A/D1060A (C_2_D-TDA) mouse otoferlin (residues 216-1931) were purified from insect cells as previously described (*16*, *84*). The final samples were concentrated to ∼8.9 mg/mL and ∼8.5 mg/mL for the wild-type and C_2_D-TDA otoferlin mutant, respectively, aliquoted, snap frozen, and stored at -80°C.

Full-length human otoferlin was purified using our laboratory protocol previously established for dysferlin and myoferlin (*84*). Briefly, infected Sf9 cells from a 1 L culture were resuspended in the Lysis buffer (50 mM HEPES-KOH, pH 7.5, 300 mM KCl, 5% (v/v) Glycerol, 4 mM DTT (Dithiothreitol), 2.5 % (w/v) DDM, 1x EDTA (Ethylenediaminetetraacetic acid)-free cOmplete protease inhibitors cocktail (Roche)), using ∼10 mL lysis buffer per g of cell pellet. The cells were lysed by sonication and incubated for 1 h 30 min at 4°C with gentle rotation. The lysate was centrifuged at 16,000 r.p.m. for 1 h at 4°C in a JA-18 rotor (Beckman Coulter) and subsequently filtered. Full-length human otoferlin was bound in batch to 3 mL of Strep-Tactin XT 4FLOW high-capacity resin (IBA Lifesciences) for 1 h at 4°C. The Strep-Tactin beads were washed with the Lysis buffer and the Binding buffer (50 mM HEPES-KOH, pH 7.5, 150 mM KCl, 5% (v/v) Glycerol, 2 mM DTT, 0.1% DDM (w/v)). In the next step, the captured otoferlin particles were eluted with the biotin-containing Elution buffer (50 mM HEPES-KOH, pH 7.5, 150 mM KCl, 5% (v/v) Glycerol, 2 mM DTT, 1 mM EDTA, 60 mM biotin, 0.1% DDM (w/v)) and subjected to anion-exchange chromatography (5 mL HiTrap Q Sepharose HP column, Cytiva). Following sample binding, the column was washed with Buffer A (25 mM HEPES-KOH, pH 7.5, 150 mM KCl, 5% (v/v) Glycerol, 2 mM DTT, 0.03-0.05% (w/v) DDM) and the samples eluted using a 0-35% linear gradient over 60 mL between Buffer A and Buffer B (25 mM HEPES-KOH, pH 7.5, 1 M KCl, 5% (v/v) Glycerol, 2 mM DTT, 0.03-0.05% (w/v) DDM). The final human otoferlin samples were concentrated to ∼1.7-4.9 mg/mL, aliquoted, snap-frozen in liquid nitrogen, and stored at -80°C. For cryo-EM analysis of human otoferlin, the detergent micelles were exchanged for a non-ionic amphipol (NAPol, Anatrace), by mixing the purified sample with a 3-fold mass excess of NAPol. The sample was then transferred to Slide-A-Lyzer dialysis cups or cassettes (10 kDa MWCO, Thermo Fisher Scientific), followed by dialysis against 2 L of A150 buffer supplemented with 1 mM DTT and 5 g SM2-Biobeads (Bio-Rad). The NAPol reconstituted human otoferlin sample was subsequently purified by size-exclusion chromatography using a Superose 6 10/300 Increase column (Cytiva) equilibrated in the Minimal Buffer (25 mM HEPES-KOH, pH 7.5, 150 mM KCl, 1.25% (v/v) Glycerol, 0.5 mM TCEP) and the peak fractions were concentrated to ∼2 mg/mL. Empty anionic MSP2N2 nanodiscs comprising 25 mol% PS were prepared by mixing the MSP2N2 scaffold with DDM-solubilized (2% (w/v)) phospholipids (45 mol% DOPC, 20 mol% DOPE, 10 mol% Cholesterol, and 25 mol% DOPS; all lipids obtained from Avanti Research) in a ∼1:160 molar ratio. MSP2N2 nanodiscs were assembled via dialysis against 2 L A150 buffer (supplemented with 5 g SM2-Biobeads) and purified by size-exclusion chromatography using a Superdex 200 10/300 Increase column (Cytiva), as described previously (*84*). For cryo-EM sample preparation, the NAPol reconstituted human otoferlin was mixed with a 2-fold molar excess of empty MSP2N2 nanodiscs in the presence of 0.5 mM CaCl_2_, incubated on ice for 30 min and chemically crosslinked in batch using 0.07% (v/v) glutaraldehyde (EMS) for 20 min. The crosslinker was quenched by adding lysine to a final concentration of 50 mM. The crosslinked complex was then purified by size-exclusion chromatography using a Superose 6 10/300 Increase column, equilibrated with the Minimal buffer supplemented with 0.5 mM CaCl_2_. The peak human otoferlin-MSP2N2 fractions were concentrated to A280∼1.2 (dataset 1 and 2) or A280∼0.9 (dataset 3) and used for cryo-EM sample preparation. Human otoferlin-MSP2N2 samples were applied to plasma-treated Quantifoil R1.2/1.3 mesh 200 grids (∼3 μL sample applied to one side of grids) and vitrified by rapid plunging into liquid ethane/propane (37%:63%) cooled by liquid nitrogen. Vitrification was performed using a Vitrobot Mark IV plunger (Thermo Fisher Scientific) operated at 4°C and 100% humidity. The cryo-EM grids were clipped and stored in liquid nitrogen until data acquisition.

### Cryo-EM data acquisition, image analysis, and model building

Cryo-EM micrographs of the human otoferlin-nanodisc complex were acquired on a Titan Krios G4 electron microscope (Collaborative Laboratory and User Facility for Electron Microscopy, Georg-August-Universität Göttingen), equipped with a Falcon 4i direct electron detector and a Selectris X energy filter. Three full-length otoferlin datasets (**Table S1**) were acquired from two cryo-EM grids vitrified from two independent preparations. Otoferlin cryo-EM movies were acquired at 165,000x magnification at the specimen level using EPU, resulting in a sampling rate of 0.72 Å/px. Cryo-EM movies were recorded at stage tilts of either 20° or 0° over an exposure time of 2.81 s, with total fluences of 39.40 e^-^/Å^2^ (20°, 8027 curated exposures, dataset 1), 39.62 e^-^ /Å^2^ (0°, 3409 curated exposures, dataset 2), or 40.13 e^-^/Å^2^ (0°, 2200 curated exposures, dataset 3). The raw camera frames were combined into 32 fractions.

All otoferlin datasets were pre-processed using cryoSPARC Live (motion correction, CTF estimation, and dose-weighting). Particles were picked from denoised micrographs using the blob/template picker. Intact otoferlin particles were identified through supervised 3D classification (Heterogeneous refinement), using an otoferlin reference and four decoy classes, and extracted in 360 px boxes before undergoing additional supervised 3D classification. Human otoferlin particles from all three datasets were combined and refined in 3D (NU-refinement), followed by reference-based motion correction, global and local CTF refinement, and additional NU-refinement with a static mask. This resulted in a 2.63 Å 3D reconstruction of full-length human otoferlin (gold-standard FSC criterion of 0.143) from a total number of 331,394 particles. The particle images used for the final refinement exhibited a good angular distribution (cFAR=0.46, SCF=0.84), enabling us to assign and model all human otoferlin C_2_ domains (C_2_B-C_2_G), except for the N-terminal C_2_A, which in otoferlin lacks Ca^2+^ and phospholipid-binding activity. To enable model building, we docked the recently determined structure of lipid-bound mouse otoferlin (216-1931) (PDB 9SFL), adjusted the model fit using ISOLDE, and manually corrected the protein model, Ca^2+^-binding sites, and recruited phospholipids using Coot and ISOLDE (*87*, *88*), followed by refinement with real_space_refine in Phenix (*89*). Accurate modelling of Ca^2+^-binding sites (C_2_C:1, C_2_D:2, C_2_F:3, and C_2_G:3) and bound phospholipids (2 phosphatidylserine headgroups resolved at the C_2_F-C_2_G interface) was enabled by omit maps generated using servalcat (*90*). The final model was validated using Molprobity in Phenix and has excellent stereochemistry (**Table S1**). As in the mouse otoferlin (216-1931) structures, the nanodisc membranes interacted tightly with the N-terminal C_2_B and the C-terminal C_2_F-C_2_G domains, inducing a tilted orientation of the ferlin ring. The structural consequences of patient-associated substitutions in human otoferlin were assessed using the recently available ThermoMPNN (*41*), as well as with DUET/SDM/mCSM and PremPS (*91*, *92*) (**Table S2**). Contact interfaces were estimated with PISA (v1.5.2) (*93*) and the length of the juxtamembrane linker between C_2_G and the transmembrane helix was estimated using ALBATROSS (*36*). Structural figures were prepared with UCSF ChimeraX (v.1.10) and PyMOL v3.

### Patch-clamp and functional imaging

#### Animals and Tissue Preparation

For the experiments we used c57BL/6N and two knock-in mouse lines *Otof ^D1060A^* (*Otof em6Bros*) and *Otof ^D990A-D996A^* (*Otof em4Bros*) lines. The knock in mouse lines were generated by site-directed CRISPR-Cas9 mutagenesis and described in detailed previously (*16*). Mice of either sex between postnatal days (P16 to P21 were sacrificed and the cochleae were extracted in modified HEPES Hanks’ solution containing 5.36 mM KCl, 141.7 mM NaCl, 1 mM MgCl_2_-6H_2_O, 0.5 mM MgSO_4_-7H_2_O, 10 mM HEPES (4-(2-hydroxyethyl)-1-piperazineethanesulfonic acid), 0.5 mg/mL L-glutamine, and 1 mg/mL D-glucose (pH 7.2, osmolarity of ∼300 mOsm). The apical coil of the organ of Corti was dissected and placed under a grid in the recording chamber. Supporting cells were removed on the modiolar site using glass pipettes in order to access IHCs and the postsynaptic boutons of type I SGNs. The experiments were performed at room temperature (21 to 25 °C).

#### Electrophysiological Recordings

Apical turns of the organs of Corti from 2-3-week-old mice were isolated in ice-cold HEPES Hank’s solution containing (in mM): 5.26 KCl, 141.7 NaCl, 0.5 MgSO_4_.7H_2_O, 10 HEPES (4-(2-hydroxyethyl) 1-piperazineethane-sulfonic acid), 1 MgCl_2_, 11.1 D-glucose and 3.42 L-glutamine, pH adjusted to around 7.2, osmolality ∼300 mOsm/kg.

#### Paired pre- and postsynaptic patch-clamp recordings

Paired pre- and postsynaptic patch-clamp recordings were performed using an EPC-10 amplifier (HEKA electronics) largely as described(*53*). Patch electrodes were positioned using PatchStar micromanipulators (Scientifica, UK). Ruptured-patch whole-cell recordings from IHCs used borosilicate pipettes with an outer diameter of 1.5 mm. Typical pipette resistance was between 5.5 and 7 MΩ. The IHC pipette solution contained 137 mM Cs-gluconate, 15 mM tetraethylammonium (TEA)-Cl, 5 mM 4-AP, 10 mM HEPES, 1 mM MgCl_2_, 0.3 mM Na_2_-GTP, 2 mM Mg-ATP, 0.8 mM ethylene glycol-bis(β-aminoethylether)-N,N,N’,N’-tetraacetic acid (EGTA), 0.4 mM 1,2-Bis(2-aminophenoxy) ethane-N,N,N′,N′-tetraacetic acid tetrakis(acetoxymethyl ester) (BAPTA) (pH 7.2, osmolarity of ∼300 mOsm. Ruptured-patch whole-cell recordings from SGN boutons contacting the IHC used borosilicate pipettes with an outer diameter of 1.0 mm and typical resistances was between 9 and 12 MΩ. The bouton pipette solution contained: 137 mM KCl, 5 mM EGTA, 5 mM HEPES, 1 mM Na_2_-GTP, 2.5 mM Na_2_-ATP, 3.5 mM MgCl_2_ and 0.1 mM CaCl_2_ (pH 7.2 and osmolarity of ∼290 mOsm). Cells was continuously perfused with an extracellular solution containing 2.8 mM KCl, 106.5 mM NaCl, 10 mM HEPES, 35 mM TEA-Cl, 1 mM CsCl, 1 mM MgCl_2_, 1.5 or 1.6 mM CaCl_2_, and 11.1 mM D-glucose (pH 7.3, osmolarity of ∼290 mOsm). Before establishing paired recordings, 1µM TTX was added to the bath solution to block voltage-gated Na^+^ channels of SGNs. For the Zn^2+^ perfusion experiments, 1 mM Zn^2+^ was slowly perfused in and out of the recording chamber, while IHCs were step depolarized for 5 ms, 10ms, 15 ms or 20 ms every 20 seconds.

Data were acquired using the Patchmaster software (HEKA electronics). The current signal was sampled at 50 kHz and filtered at 10 kHz. IHC and SGN boutons were voltage-clamped at −77 mV and −74 mV, respectively. Holding potentials were corrected by the liquid junction potential (17 mV for IHCs and 4 mV for SGN boutons). Ca^2+^ current recordings were leaks subtracted using a P/n protocol. The series resistance of the IHCs was: 15.43 ± 1.33 MΩ: n = 27, WT; 15.36 + 1.43 MΩ, n = 11, *Otof*^D1060A^; 14.57 ± 0.81 MΩ, n = 22, *Otof*^D990-996A^. Because of the imprecise estimation of the R_s_ in case of a relatively small cell by the patch clamp amplifier, the apparent series resistance of the bouton was calculated offline from the capacitive transient in response to a 10 mV test pulse (*47*). SGN bouton Rs was estimated to be 83.52 MΩ ±-4.95 MΩ (n = 27, WT); 80.01 MΩ ± 10.99 MΩ (n= 12, *Otof*^D1060A^), 91.32 MΩ ± 5.32 MΩ (n = 22, *Otof*^D990-996A^).

#### Data Analysis

Electrophysiological data were analyzed using the IgorPro 6 Software Package (Wavemetrics), Fitmaster (HEKA), and Excel. Ca^2+^ (Q_Ca_) and EPSC charge (Q_EPSC_) were estimated by taking the integrals of the presynaptic Ca^2+^ currents and the postsynaptic EPSCs. Ca^2+^-dependence of release was determined by fitting the Q_EPSC_ vs. IHC Q_Ca_ plots with a power function: Q_EPSC_ = f(Q_Ca_)m, Where f corresponds to the factor and m corresponds to the Ca^2+^ cooperativity.

Data were prepared for presentation using Igor Pro 6.0. Statistical significance was assessed in Igor Pro 6.0 using two sample T- or Wilcoxon signed-rank test depending on randomness and variances. Wald–Wolfowitz runs test for randomness and F test for variances. Data are expressed as mean ± SEM.

#### Membrane capacitance Recordings

Membrane capacitance (C_m_) recordings were perfomed in the perforated-patch technique (*26*) and used modified Ringer’s solution containing (in mM): 2.8 KCl, 104.7 NaCl, 35 TEA-Cl (tetraethylammonium chloride), 10 HEPES, 1 CsCl, 1 MgCl_2_, 11.1 D-glucose, 3 CaCl_2_, pH adjusted to around 7.2 and osmolality ∼300 mOsm/kg. The clean exposed basolateral surface of IHCs was patch-clamped in perforated patch configuration using an EPC-10 amplifier (HEKA Electronics, Germany) controlled by Patchmaster software at room temperature, as described previously(*49*). The pipette solution contained (in mM): 137 Cs-gluconate, 10 TEA-Cl, 10 4-aminopyridine, 10 HEPES, 1 MgCl_2_, 0.8 EGTA, 0.4 BAPTA-Cs, 2 Mg-ATP, 0.3 Na-GTP, and 300 µg/ml of amphotericin B, pH adjusted to 7.2 using HCl and osmolality ∼290 mOsm/kg. Cells were kept at a holding potential of -84 mV. All voltages were corrected for liquid junction potential (14 mV) offline. Currents were leak corrected using a p/10 protocol. Recordings were discarded when the leak current exceeded -40 pA or series resistance exceeded 40 MΩ. Increments in membrane capacitance (ΔC_m_, Lindau-Neher technique(*94*)) were elicited by IHC depolarization to the potential for maximal Ca^2+^-influx (-14 mV) for 20 ms. Successive stimuli were acquired at an interval of 30-40 s. After the baseline data was acquired (3-5 first stimuli), 1 mM Zn^2+^ was slowly perfused in and out of the recording chamber. For analysis, capacitance traces were averaged over 400 ms before and after the depolarization (skipping the first 100 ms after the end of depolarization. The traces were subjected to 5 pass binomial smoothing using Igor Pro 6 (WaveMetrics Inc., Lake Oswego, USA) for display. Normalized ΔC_m_ vs. Q_Ca_ were plotted and power function (norm. ΔC_m_ = A(norm. Q_Ca_)^m^) fits were done in Python employing the Levenberg-Marquardt algorithm.

### *In vivo* juxtacellular recordings from single SGNs

Mice (12 – 18 weeks, average age: 13 weeks) were anesthetized by inhalation of isoflurane via a face mask (5% vol for induction, 0.5 – 3.0% vol. for maintenance, delivered in air, pure oxygen, or a mixture of air and oxygen). Analgesia was achieved using subcutaneous injections of buprenorphine (0.1 mg/kg, repeated every 4 hours) and carprofen (5 mg/kg, administered only once at the beginning of the experiment). The animals were maintained at 37°C throughout the experiment using a custom-made heating pad with a rectal temperature probe and placed on a vibration isolation table in a sound-proof chamber (IAC GmbH, Niederkrüchten, Germany). The depth of the anesthesia was regularly monitored by the absence of hind limb withdrawal reflexes and anesthesia levels were adjusted as needed. For the juxtacellular recordings from the auditory nerve, a tracheostomy was performed using a silicon tube to support breathing throughout the experiment and later stereotactic head fixation. To ensure constant flow of isoflurane, the face mask delivering the anesthetic was held in close proximity to the face and tracheal opening of the animals throughout this procedure until the silicone tube was inserted and secured in the tracheal opening. The animals were then rapidly positioned in a custom-designed stereotactic head holder and a 3D-printed adaptor was attached to the face mask to efficiently deliver the isoflurane directly to the tracheostomy tube until the end of the experiment. After positioning the animal in the stereotactic head holder, the pinnae were removed, the scalp was reflected, and part of the left occipital bone was removed. This procedure then allowed for a partial aspiration of the cerebellum to expose the anterior semicircular canal as a landmark for electrode positioning.

The procedure of juxtacellular recordings from SGNs has been described previously (*95*). Glass microelectrodes (∼50 MΩ, back-filled with 3 M NaCl and containing a silver chloride recording electrode) were advanced step-wise through the posterior end of the anteroventral cochlear nucleus using an LN Mini 55 micro-manipulator (Luigs & Neumann, Germany), aiming toward the internal auditory canal. Acoustic stimulation was provided by an open field Avisoft ScanSpeak Ultrasonic Speaker (Avisoft Bioacoustics, Germany). 50 ms noise bursts served as search stimuli. The spiking responses of isolated sound-responsive neurons were detected and recorded using TDT system III hardware and amplified using ELC-03XS amplifier (NPI Electronic, Tamm, Germany), filtered using a bandpass filter (300-3000 Hz).

### Analysis of in vivo electrophysiology data

Offline analysis was performed using visually established thresholds and waveform-based spike detection by a custom-written MATLAB script. Responses from putative SGN axons were distinguished from cochlear nucleus neurons based on their stereotactic position, peristimulus time histogram (PSTH), regularity of firing, first spike latency, and spike waveform (*95*, *96*). Statistical analysis was performed with GraphPad Prism (11.0.2). Normality of data was assessed with the Kolmogorov-Smirnov test with Lillifore’s correction and equality of variance was assessed using the Brown-Forsythe test. Group comparisons were performed using a One-way ANOVA with Dunnett’s multiple comparisons to control or using a Kruskal-Wallis test with Dune’s multiple comparisons to control when the assumptions of normality or equality of variance were violated.

### Electron microscopy

High-pressure freezing and freeze-substitution (HPF/FS) was performed as described previously (*18*). Cochleae from three *Otof^D1060A^* mice and two C57BL6/N wild-type mice in the age of 4 weeks were dissected in ice-cold HEPES Hank’s solution (5.36 mM KCl, 141.7 mM NaCl, 1 mM MgCl_2_, 10 mM HEPES buffer, 0.5 mM MgSO_4_×7 H_2_O, pH = 7.2, osmolarity 280-290 mm; 11.1 mM glucose, 3.4 mM L-glutamine shortly before use). In brief, the apical turns of the organs of Corti were mounted onto type A specimen carriers (Leica Microsystems, Wetzlar, Germany; 3 mm in diameter and 0.2 mm in depth). The flat side of type B specimen carriers (Leica Microsystems, Wetzlar, Germany; 3 mm in diameter and 0.3 mm in depth), was coated with 1-hexadecene (Sigma-Aldrich, Germany) and subsequently placed onto the type A carriers containing one organ of Corti in HEPES Hank’s solution. The assembled carriers were then inserted into the middle plate together with the cartridges in the high-pressure freezer HPM100 (Leica Microsystems, Wetzlar, Germany) after removing excess liquid was removed using filter paper. The frozen tissue was subsequently stored in liquid nitrogen until further processing. Freeze-substitution of the high-pressure-frozen samples was performed using the EM AFS2 system (Leica Microsystems, Wetzlar, Germany) as described in (*18*, *97*). In brief, the samples were incubated in 0.1% (w/v) tannic acid in acetone at −90°C for 4 days, followed by three washing steps with acetone at −90°C, each lasting 1 h. Subsequently, the samples were incubated in 2% (w/v) osmium tetroxide in acetone at −90°C for 7 h. The temperature was then gradually increased to 4°C over a period of 33.4 h. Following this incubation, the osmium tetroxide solution was removed, and the samples were washed three times with acetone for 1 h per wash before being brought to room temperature. Finally, the samples were infiltrated with and embedded in epoxy resin EMbed-812 (EPON-812 replacement, 21.4 g glycid ether 100, 14.4g DDSA, 11.3 g MNA, accelerator: 0.84 ml DMP-30). Resin infiltration was carried out using a 1:1 mixture of epoxy resin and acetone for 3–6 h, followed by incubation in 100% epoxy resin overnight and for an additional 3–6 h on the following day. Polymerization was performed at 70°C for at least 48 h. For electron tomography, 250 nm semithin sections were cut with a diamond knife (DiATOME, Nidau, Switzerland) using an EM UC7 (Leica Microsystems, Wetzlar, Germany) ultramicrotome and subsequently mounted onto Formvar-coated 100-mesh copper grids and subsequently post-stained with UranyLess solution (DM22409, EMS, Science Services GmbH). Next, 10 nm gold particles were applied to both sides of the grids to serve as fiducial markers. Ribbon synapses were prescreened using 2D electron microscopy at 80 kV with a JEOL JEM1011 transmission electron microscope (JEOL, Freising, Germany) equipped with a Gatan Orius SC1000A camera (Gatan, Munich, Germany) using the DigitalMicrograph software. Electron tomograms were acquired at 200 kV as single-axis tilt series on a JEOL JEM-2100Plus transmission electron microscope equipped with a 20 MP XAROSA bottom-mounted CMOS TEM camera (EMSIS, Münster, Germany). After identifying ribbon synapses using the RADIUS software (EMSIS, Münster, Germany), tilt series acquisition was performed using the Serial-EM software package (*98*), and tomographic reconstructions were subsequently generated using Etomo within the IMOD software package (*99*).

#### Analysis of electron tomography data

Synaptic vesicles (SVs), synaptic ribbons, presynaptic densities, and active zone (AZ) membranes were semi-automatically segmented using SynapseNet (*100*). After automated segmentation, all models were subsequently reviewed and manually corrected in napari (*101*). Distances between individual SVs and the relevant segmented structures were calculated automatically, allowing SVs to be classified into two distinct morphological pools: ribbon-associated synaptic vesicles (RA-SVs), defined as vesicles located within 80 nm of the synaptic ribbon, and membrane-proximal synaptic vesicles (MP-SVs), defined as vesicles located within 100 nm laterally of the presynaptic density and with a maximum distance of 50 nm from the vesicle to the AZ membrane, as described previously (*97*). Within the MP-SV pool, docked vesicles were identified based on direct contact with the AZ membrane, corresponding to an SV-to-membrane distance of 0-2 nm. Pool assignments were subsequently reviewed and manually corrected in napari. SVs which were not directly exposed to the ribbon or membrane, i.e. in the ‘second row’ were excluded from the RA-SV and MP-SV pool. In addition, the classification of docked vesicles was manually adjusted to account for minor segmentation inaccuracies that could affect distance-based assignments. In cases of two ribbons present at one AZ, these were treated as one synapse sharing the vesicle pools. Based on the resulting pool assignments and distance measurements, the numbers of RA-SVs, MP-SVs, and docked SVs, as well as the proportion of docked vesicles within the MP-SV pool, were quantified (**Fig. S8, B–E**). Furthermore, the distances of MP-SVs to the AZ membrane and presynaptic density were analyzed **(Fig. S8, F and G).**

### Immunohistochemistry and Imaging

Mice from 12 to 15 months old were deeply anesthetized with CO2 and euthanized by decapitation for immediate dissection of the cochleae in PBS followed by fixation with 4% formaldehyde (in PBS) for 60 min on ice. The organs of Corti were dissected and washed three times in PBS at room temperature. The blocking and permeabilization of the tissue were performed with goat serum dilution buffer [GSDB: 16% normal goat serum, 450 mM NaCl, 0.3% Triton X-100, and 20 mM phosphate buffer (pH ∼ 7.4)] for 1 hour at room temperature. Samples were then incubated with primary antibodies (diluted in GSDB) overnight at 4°C in a wet chamber and were washed three times for 10 min in wash buffer [450 mM NaCl, 0.3% Triton X-100, and 20 mM phosphate buffer (pH ∼ 7.4)]. This was followed by incubation with secondary antibodies (diluted in GSDB) for 1 hour in a light-protected wet chamber. Last, the samples were washed three times for 10 min in wash buffer and 10 min in 5 mM Phosphate Buffer before mounting onto glass slides with a drop of fluorescence mounting medium (Mowiol 4-88, Carl Roth, Karlsruhe, Germany) and covered with thin glass coverslips. Organs of Corti from mutant and control mice were always processed in parallel. The following primary antibodies were used: mouse anti-otoferlin (Abcam, ab53233) to label otoferlin, chicken anti-calretinin (Synaptic Systems, 214106) as a context marker to label IHCs, rabbit anti-Ribeye A-domain (Synaptic Systems, 192103) to label presynaptic ribbon structures in the *Otof^D990A^* and *Otof^D990-996A^* mutants and corresponding controls. The following secondary antibodies from goat were used: STAR 635P-conjugated goat anti-mouse (abberior, ST635P-1001), STAR 580-conjugated goat anti-rabbit, Alexa Fluor 488-conjugated goat anti-chicken (Invitrogen, A-11039).

Images were acquired in confocal mode using an Abberior Instruments Expert Line STED microscope (Abberior Instruments GmbH, Göttingen, Germany). We used lasers at 488, 561, and 640 nm for excitation. 1.4 numerical aperture (NA) 100× or 0.8 NA 20× oil immersion objectives were used. Confocal stacks were acquired using Imspector Software (Abberior Instruments GmbH, Göttingen, Germany; pixel size = 70 nm by 70 nm in xy, 200 nm in z). The laser excitation powers and microscope/detector settings were constant for all the samples. The acquired images were z-projected as maximum intensity values and adjusted for brightness and contrast with NIH ImageJ software. For line profile analysis, a z-plane with sharpest cell boundaries was chosen based on the context marker, and a line (width of 25 pixels) was drawn from the top to the bottom of the cell orthogonally to basal membrane. The mean value over the 25 pixels of the line width was then calculated for every coordinate across the cell in the channel of the context marker and of the otoferlin staining. The cell boundaries were estimated based on the context marker. The intensity values were normalized per staining round by the peak otoferlin intensities averaged over WT IHCs processed in parallel. For synaptic ribbon number estimates, the Spots tool of Imaris (Oxford instruments) was used.

### Quantification and Statistical Analysis

Data were analyzed using Wavemetrics Igor Pro, Python or GraphPad Prism. Normality of data was assessed with the Kolmogorov-Smirnov test and equality of variances in normally distributed data was assessed with the Brown-Forsythe test or the F-test. Differences between two groups were evaluated for significanceusing the two-tailed unpaired Student’s t-test, or, when not normally distributed and/or variance was unequal, the unpaired two-tailed Wilcoxon signed rank test. P-values were corrected for multiple comparisons using the Bonferroni method. Group comparisons were performed using a One-way ANOVA with Dunnett’s multiple comparisons to control or using a Kruskal-Wallis test with Dunn’s multiple comparisons to control when not normally distributed. The statistical details of individual experiments including the n values can be found in the figure legends.

## Supporting information

Supplementary_all

## Acknowledgments

We thank Christiane Senger-Freitag, Sandra Gerke, Sina Langer, Sonja Blüme, and Patricia Räke-Kügler for excellent technical and administrative support. We are grateful to Drs. Tat Cheung Cheng and Ruben Fernandez-Busnadiego for supporting cryo-EM data acquisition.

## Author contributions

Conceptualization, T.M., C.C., A.T. and N.B.; Methodology, N.B., C.C., T.M., N.S., and C.W.; Investigation, N.B., C.C., A.T., N.E., H.C., G.Ü., K.E., D.O.; Validation, T.M., C.C., B.V., C.W., N.S.; Formal analysis, N.B., C.C., A.T., N.E., H.C., G.Ü., K.E. Data curation, T.M., C.C., B.V., C.W., N.B. (key author for patch-clamp), C.C. (key author for structural and functional analysis of purified otoferlin) and A.T. (key author for *in vivo* electrophysiology) contributed equally. Writing—original draft, T.M., N.B., C.C., A.T., Writing—review & editing, all authors; Visualization, N.B., C.C., A.T., N.E, G.Ü., K.E.; Funding acquisition, T.M., C.C., B.V., N.S., and C.W.; Resources, T.M., C.C., B.V., N.S., and C.W.; Supervision, T.M., B.V., N.S., and C.W.; Project administration, T.M.

## Data and materials availability

All data are available in the main text or the supplementary materials. Source data will be uploaded on Zenodo (link pending). The final cryo-EM maps and models were deposited in the EMDB and PDB under the accession codes EMD-100199 and PDB 34WE/pdb_000034we, respectively.

**bias**

## Supplementary Materials

The PDF file includes:

Figs. S1 to S9

Tables S1 to S3

