## Supplementary_all for "Molecular basis and functional implications of calcium cooperativity of synaptic vesicle fusion in sensory hair cells"

*Corresponding author. Email: tmoser@gwdg.de


This PDF file includes:

Figs. S1 to S9

Tables S1-S3

### Supplementary Figure S1.

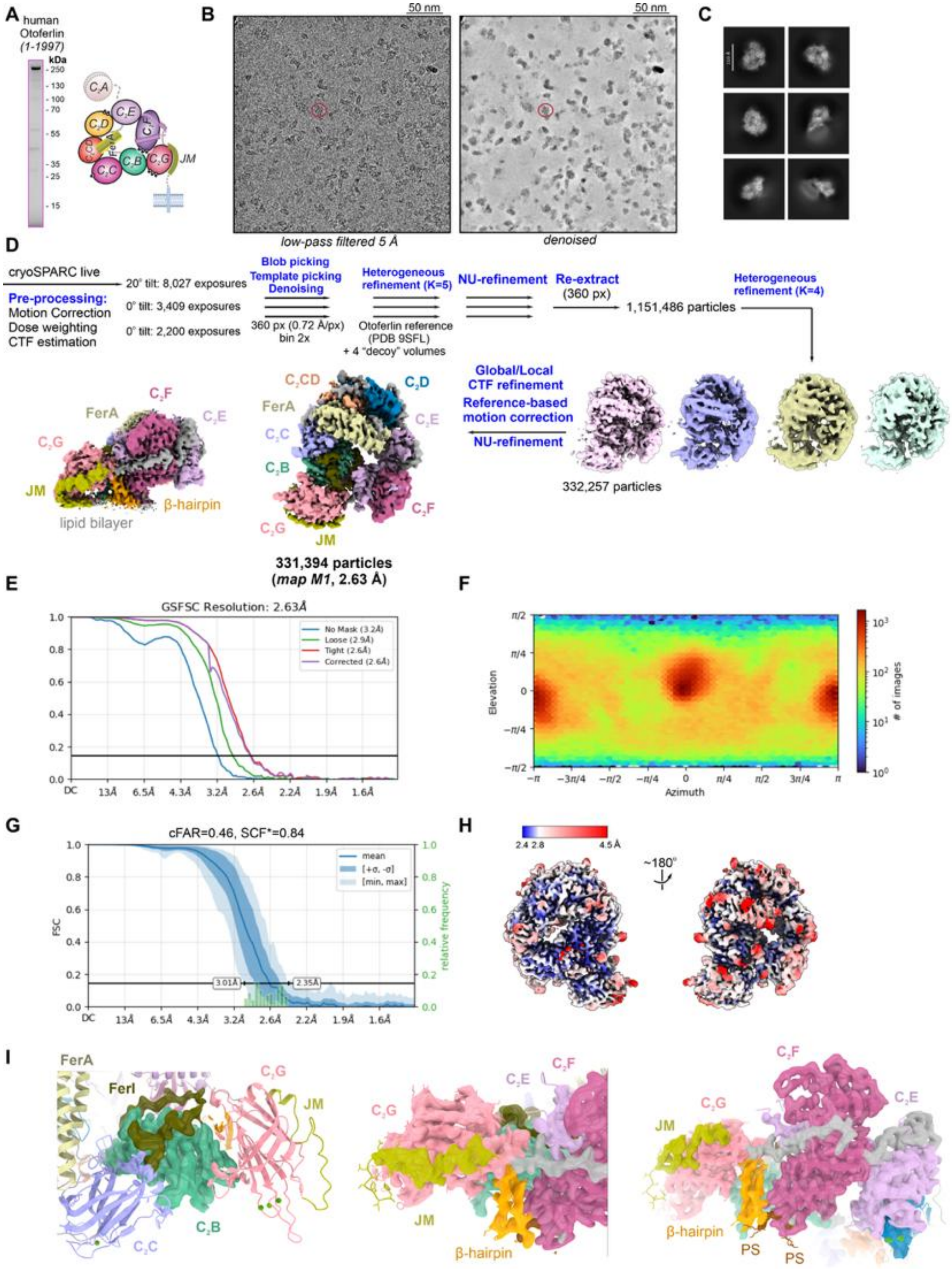

**Supplementary Figure S1. Cryo-EM image analysis of the full-length human otoferlin-nanodisc complex (25 mol% PS).** Related to Fig. 1

**A.** SDS-PAGE analysis of purified full-length human otoferlin (residues 1-1997). A schematic of otoferlin, depicting the resolved domains, is shown on the left.

**B.** Cryo-EM micrograph (low-pass filtered to 5 Å and denoised) of vitrified human otoferlin in complex with an MSP2N2 nanodisc (25 mol% PS). A nanodisc-bound otoferlin particle is circled.

**C.** 2D class averages of the human otoferlin-nanodisc complex. Note that the nanodisc interacts only with the N-terminal $C_2B$ and the C-terminal $C_2$ domains of otoferlin ($C_2F$-$C_2G$).

**D.** Cryo-EM processing schematic for the human otoferlin-nanodisc complex. The resolution of the final map, estimated using gold-standard Fourier shell correlation (FSC) criterion (FSC=0.143), is indicated. The final map is coloured according to the modelled domains.

**E.** Fourier shell correlation (FSC) curves between human otoferlin cryo-EM half-maps. The global resolution was estimated using the gold-standard FSC criterion (FSC=0.143).

**F.** Angular distribution of the human otoferlin particles contributing to the final reconstruction. Red indicates a higher number of particle images.

**G.** Directional resolution and Fourier sampling of the human otoferlin cryo-EM maps. The conical FSC, conical FSC area ratio (cFAR), and sampling compensation factor ($SCF^*$) were calculated and plotted using cryoSPARC.

**H.** Local resolution of the lipid-bound human otoferlin cryo-EM map (map M1). The otoferlin cryo-EM map is shown in two orientations and coloured according to the local resolution estimates. Blue indicates higher map resolution.

**I.** Cryo-EM densities of the nanodisc-interacting $C_2B$, $C_2F$, and $C_2G$ domains. The cryo-EM map is shown as a transparent surface contoured around the final otoferlin model.

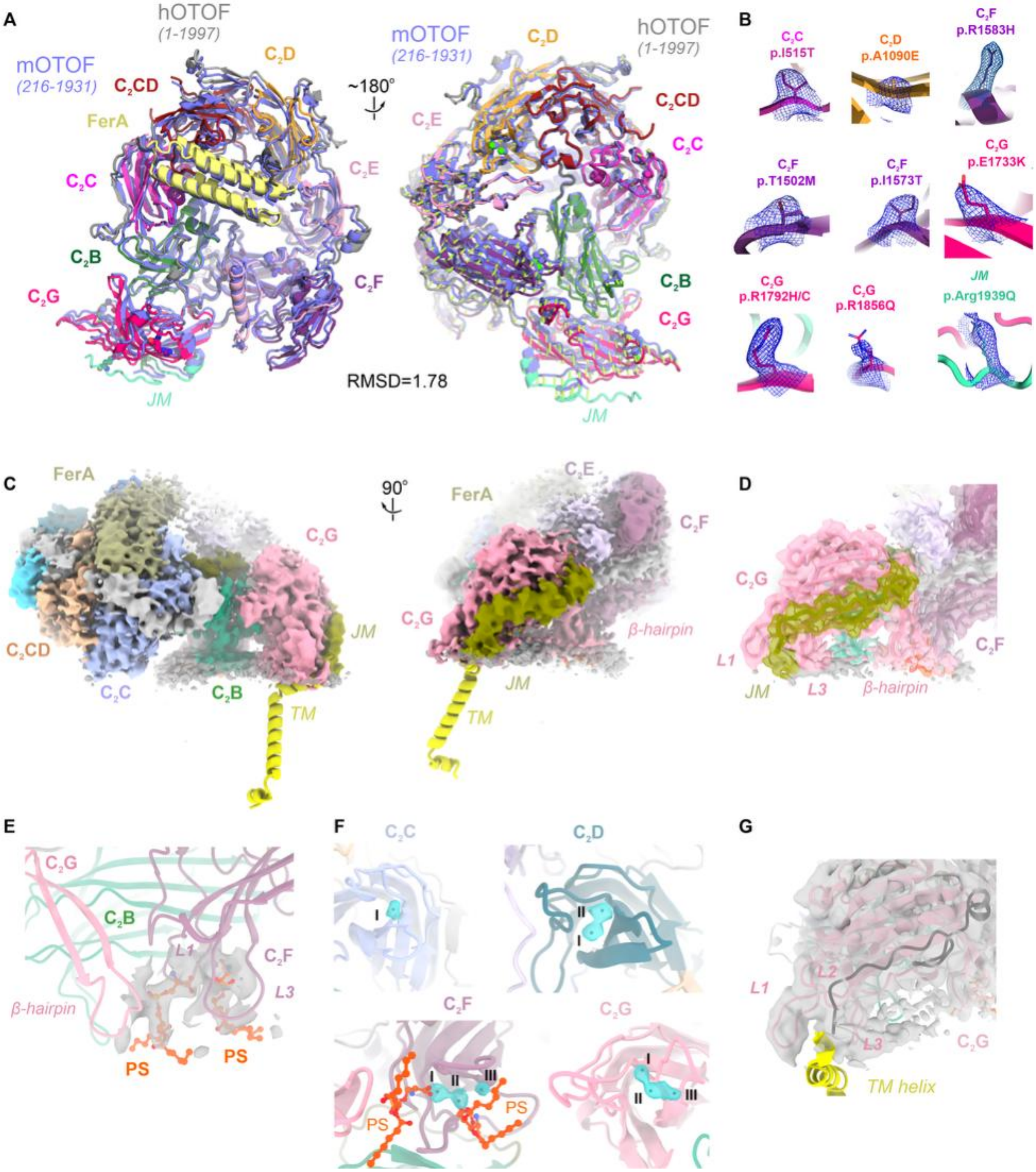


**Supplementary Figure S2. Comparison between the cryo-EM structures of human and mouse otoferlin.** Related to Figs. 1 and 2

**A.** Structural comparison of the full-length human and mouse otoferlin (residues 216-1931, PDB 9SFL) structures in their closed, lipid-bound states. The structures were aligned based on the $Fer^{core}$ module ($C_2C$-$C_2D$). Differences in the conformations of the $C_2$ domains between human and mouse otoferlin are indicated by light green lines.

**B.** Cryo-EM densities of selected, patient-associated otoferlin residues. The residues are shown in stick representation together with the corresponding contoured cryo-EM densities.

**C.** Hypothetical location of the transmembrane helix of human otoferlin. The AlphaFold-derived model of the otoferlin transmembrane helix was with the human otoferlin cryo-EM structure using the resolved $C_2G$-JM module as a reference. In this position, the transmembrane helix appears to insert into the lipid membrane close to the $C_2G$ and JM (juxtamembrane) binding sites. Human otoferlin is shown as a colour-coded cryo-EM map.

**D.** The juxtamembrane (JM) region of human otoferlin, shown both as model and cryo-EM map. The top loops of the $C_2G$ domains are indicated.

**E-F.** Modelled phospholipid headgroups and $Ca^{2+}$-binding sites in the human otoferlin structure. Human otoferlin coordinates a total of nine $Ca^{2+}$ ions and recruits two phosphatidylserine (PS). The $Ca^{2+}$ sites and PS molecules are shown together with the corresponding contoured cryo-EM densities.

**G.** Orientation of the JM region and the modelled transmembrane helix relative to the membrane plane (see also panel C).

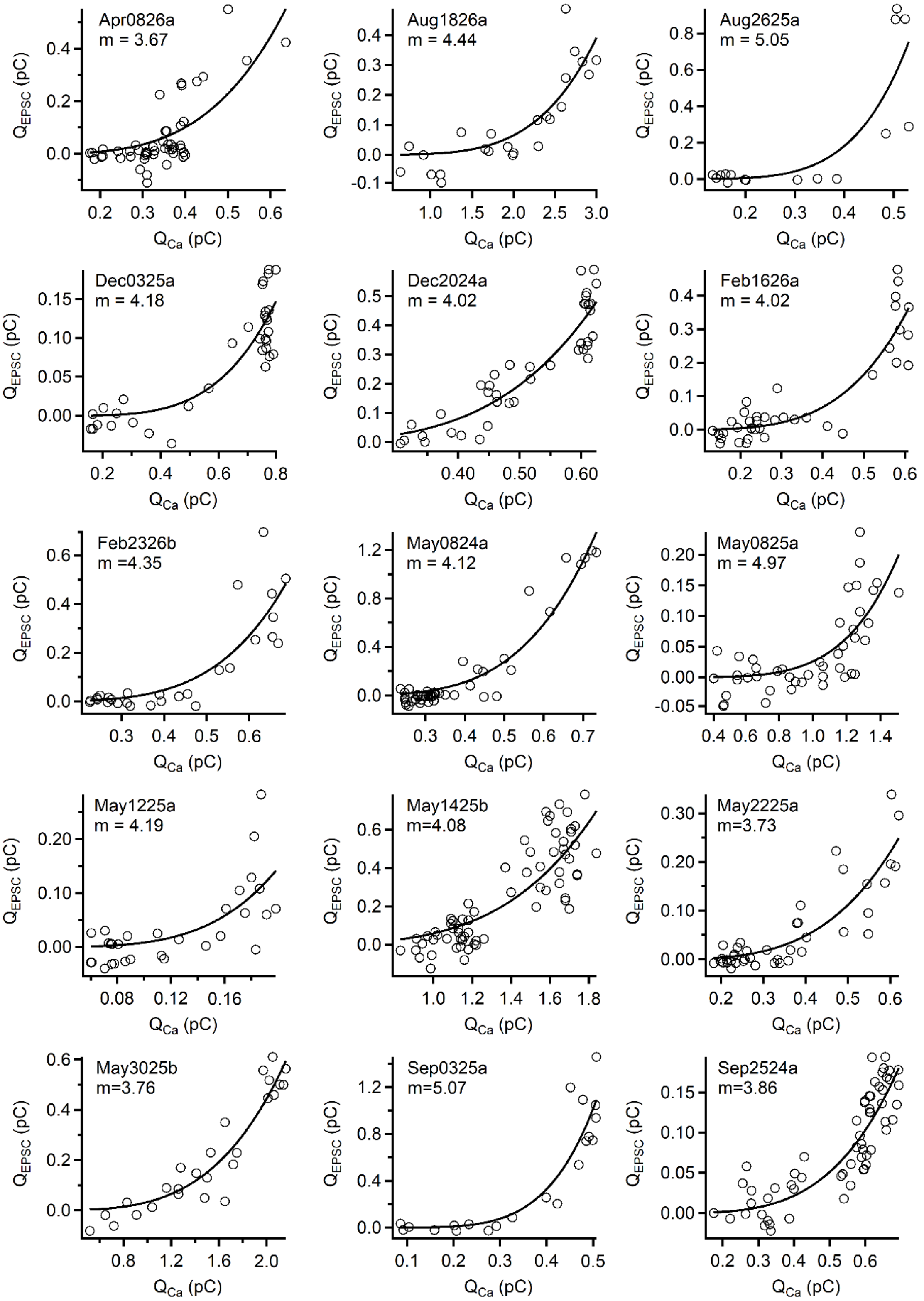

Apr0826a
m = 3.67
Q_EPSC (pC)
0.4
0.2
0.0
0.2 0.3 0.4 0.5 0.6
Q_Ca (pC)
Aug1826a
m = 4.44
Q_EPSC (pC)
0.4
0.3
0.2
0.1
0.0
-0.1
1.0 1.5 2.0 2.5 3.0
Q_Ca (pC)
Aug2625a
m = 5.05
Q_EPSC (pC)
0.8
0.6
0.4
0.2
0.0
0.2 0.3 0.4 0.5
Q_Ca (pC)
Dec0325a
m = 4.18
Q_EPSC (pC)
0.15
0.10
0.05
0.00
0.2 0.4 0.6 0.8
Q_Ca (pC)
Dec2024a
m = 4.02
Q_EPSC (pC)
0.5
0.4
0.3
0.2
0.1
0.0
0.40 0.50 0.60
Q_Ca (pC)
Feb1626a
m = 4.02
Q_EPSC (pC)
0.4
0.3
0.2
0.1
0.0
0.2 0.3 0.4 0.5 0.6
Q_Ca (pC)
Feb2326b
m =4.35
Q_EPSC (pC)
0.6
0.4
0.2
0.0
0.3 0.4 0.5 0.6
Q_Ca (pC)
May0824a
m = 4.12
Q_EPSC (pC)
1.2
0.8
0.4
0.0
0.3 0.4 0.5 0.6 0.7
Q_Ca (pC)
May0825a
m = 4.97
Q_EPSC (pC)
0.20
0.15
0.10
0.05
0.00
-0.05
0.4 0.6 0.8 1.0 1.2 1.4
Q_Ca (pC)
May1225a
m = 4.19
Q_EPSC (pC)
0.20
0.10
0.00
0.08 0.12 0.16
Q_Ca (pC)
May1425b
m=4.08
Q_EPSC (pC)
0.6
0.4
0.2
0.0
1.0 1.2 1.4 1.6 1.8
Q_Ca (pC)
May2225a
m=3.73
Q_EPSC (pC)
0.30
0.20
0.10
0.00
0.2 0.3 0.4 0.5 0.6
Q_Ca (pC)
May3025b
m=3.76
Q_EPSC (pC)
0.6
0.4
0.2
0.0
0.8 1.2 1.6 2.0
Q_Ca (pC)
Sep0325a
m=5.07
Q_EPSC (pC)
1.2
0.8
0.4
0.0
0.1 0.2 0.3 0.4 0.5
Q_Ca (pC)
Sep2524a
m=3.86
Q_EPSC (pC)
0.15
0.10
0.05
0.00
0.2 0.3 0.4 0.5 0.6
Q_Ca (pC)

**Supplementary Figure S3. Estimating the $Ca^{2+}$ dependence of SV release for each individual paired recording of *$Otof^{WT}$***. Related to Figure 3. Scatter plots of the EPSC charges ($Q_{EPSC}$) vs. the corresponding $Ca^{2+}$ current integrals ($Q_{Ca}$) in response to 5 ms (Apr0826a, Aug2625a, Dec0325a, Dec2024a, Feb1626a, May0824a, May1225a, May2225a, Sep0325a, Sep2524a), 10 ms (Feb2326b) or 20 ms (Apr1826a, May0825a, May1425b, May3025b) step depolarizations for each individual pair during slow bath perfusion of 1 mM $Zn^{2+}$. Extracellular $Ca^{2+}$ concentration was 1.5 mM for all experiments except for cells Dec2024a, May0824a, Sep2524a in which it was 1.6 mM. The solid line is a least-squares fit of a power function ($Q_{EPSC} = a(Q_{Ca})^m$) to each pair.

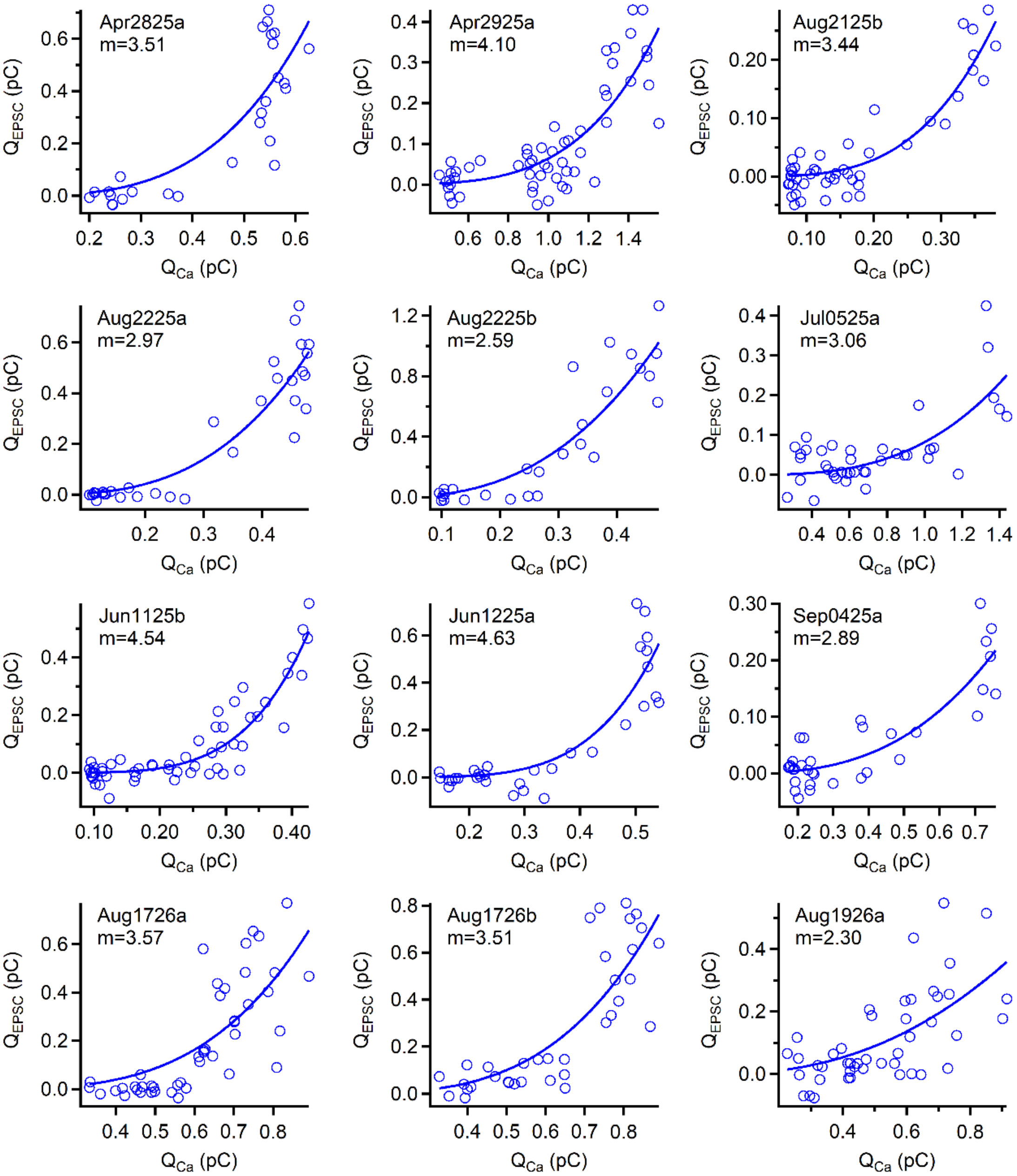


**Supplementary Figure S4: Estimating the $Ca^{2+}$ dependence of SV release in each individual pair of $Otof^{D1060A}$.** Related to Figure 3. Scatter plots of the EPSC charges ($Q_{EPSC}$) vs. the corresponding $Ca^{2+}$ current integrals ($Q_{Ca}$) in response to 5 ms step depolarizations - except for cell Apr2925a (20ms) and cells Aug1926a and Aug1726a in which it was 10ms - for each individual pair during slow bath perfusion of 1 mM $Zn^{2+}$. Extracellular $Ca^{2+}$ concentration was 1.5 mM. The solid line is a least-squares fit of a power function ($Q_{EPSC} = a(Q_{Ca})^m$) to each pair.

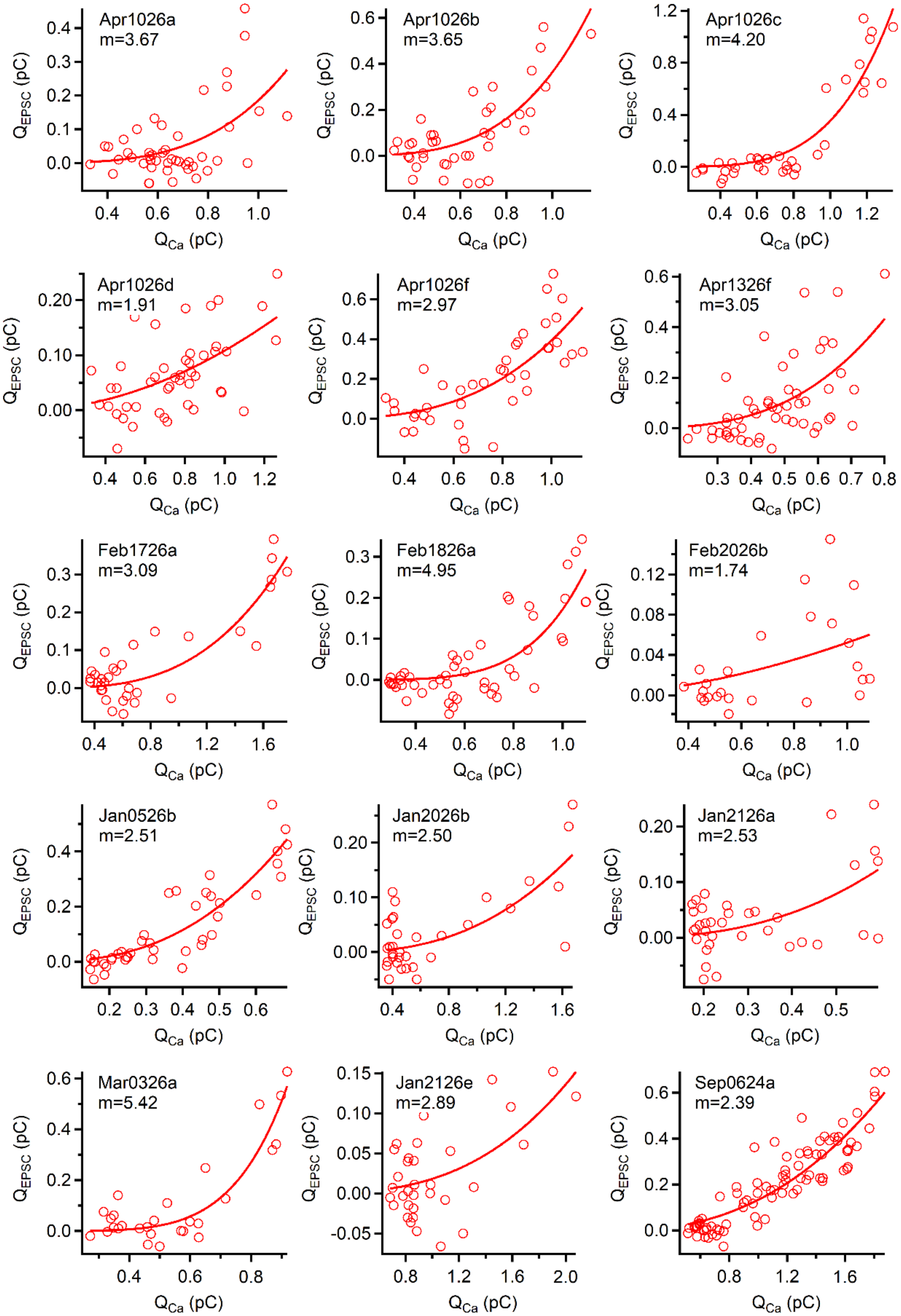

Apr1026a
m=3.67
$Q_{EPSC}$ (pC)
0.4 0.3 0.2 0.1 0.0
0.4 0.6 0.8 1.0
$Q_{Ca}$ (pC)
Apr1026b
m=3.65
$Q_{EPSC}$ (pC)
0.6 0.4 0.2 0.0
0.4 0.6 0.8 1.0
$Q_{Ca}$ (pC)
Apr1026c
m=4.20
$Q_{EPSC}$ (pC)
1.2 0.8 0.4 0.0
0.4 0.6 0.8 1.0 1.2
$Q_{Ca}$ (pC)
Apr1026d
m=1.91
$Q_{EPSC}$ (pC)
0.20 0.10 0.00
0.4 0.6 0.8 1.0 1.2
$Q_{Ca}$ (pC)
Apr1026f
m=2.97
$Q_{EPSC}$ (pC)
0.6 0.4 0.2 0.0
0.4 0.6 0.8 1.0
$Q_{Ca}$ (pC)
Apr1326f
m=3.05
$Q_{EPSC}$ (pC)
0.6 0.4 0.2 0.0
0.3 0.4 0.5 0.6 0.7 0.8
$Q_{Ca}$ (pC)
Feb1726a
m=3.09
$Q_{EPSC}$ (pC)
0.3 0.2 0.1 0.0
0.4 0.8 1.2 1.6
$Q_{Ca}$ (pC)
Feb1826a
m=4.95
$Q_{EPSC}$ (pC)
0.3 0.2 0.1 0.0
0.4 0.6 0.8 1.0
$Q_{Ca}$ (pC)
Feb2026b
m=1.74
$Q_{EPSC}$ (pC)
0.12 0.08 0.04 0.00
0.4 0.6 0.8 1.0
$Q_{Ca}$ (pC)
Jan0526b
m=2.51
$Q_{EPSC}$ (pC)
0.4 0.2 0.0
0.2 0.3 0.4 0.5 0.6
$Q_{Ca}$ (pC)
Jan2026b
m=2.50
$Q_{EPSC}$ (pC)
0.20 0.10 0.00
0.4 0.8 1.2 1.6
$Q_{Ca}$ (pC)
Jan2126a
m=2.53
$Q_{EPSC}$ (pC)
0.20 0.10 0.00
0.2 0.3 0.4 0.5
$Q_{Ca}$ (pC)
Mar0326a
m=5.42
$Q_{EPSC}$ (pC)
0.6 0.4 0.2 0.0
0.4 0.6 0.8
$Q_{Ca}$ (pC)
Jan2126e
m=2.89
$Q_{EPSC}$ (pC)
0.15 0.10 0.05 0.00 -0.05
0.8 1.2 1.6 2.0
$Q_{Ca}$ (pC)
Sep0624a
m=2.39
$Q_{EPSC}$ (pC)
0.6 0.4 0.2 0.0
0.8 1.2 1.6
$Q_{Ca}$ (pC)

**Supplementary Figure S5: Estimating the $Ca^{2+}$ dependence of SV release in each individual pair of *Otof*$^{D990-996A}$.** Related to Figure 3. Scatter plots of the EPSC charges ($Q_{EPSC}$) vs. the corresponding $Ca^{2+}$ current integrals ($Q_{Ca}$) in response to 5 ms (Jan0526b, Jan2126a, Mar0326a), 10 ms (Apr1026a, Apr1026b, Apr1026c, Apr1026d, Apr1026f, Apr1326f, Feb1826a), 15 ms (Feb1726a, Jan2026b, Jan2126e) or 20 ms (Feb2026b, Sep0624a) step depolarizations for each individual pair during slow bath perfusion of 1 mM $Zn^{2+}$. Extracellular $Ca^{2+}$ concentration was 1.5 mM for all experiments except for cell Sep0624a in which it was 1.6 mM. The solid line is a least-squares fit of a power function ($Q_{EPSC} = a(Q_{Ca})^m$) to each pair.

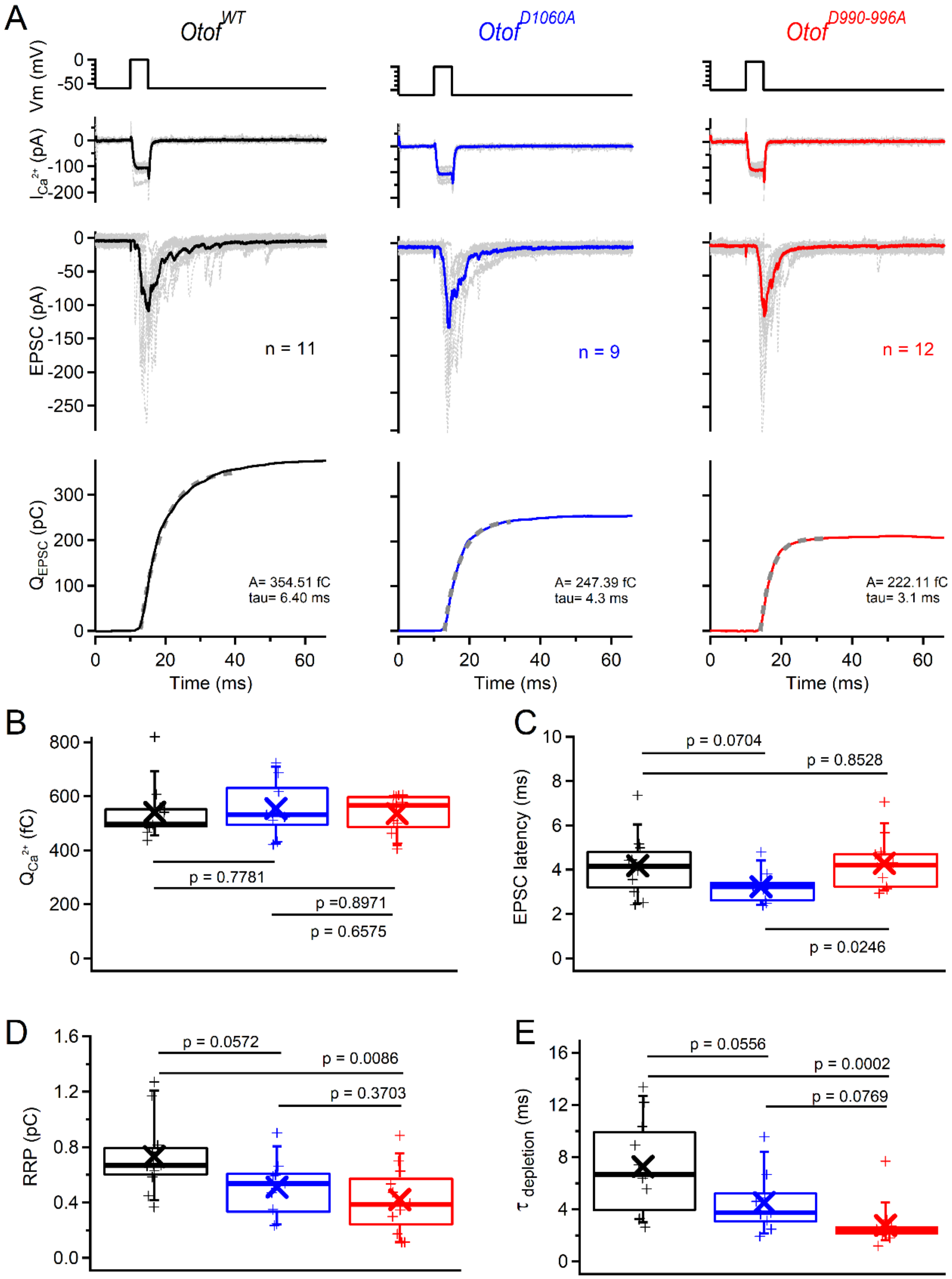


**Supplementary Figure S6. Analysis of synchronous SV release by paired recordings from $Otof^{WT}$, $Otof^{D1060A}$ and $Otof^{D990\text{-}996A}$ synapses**

**A**: IHC $Ca^{2+}$ influx ($I_{Ca}$) and concomitant SV release (EPSC) were triggered by a 5 ms voltage pulse from -77 mV to -17 mV (top trace). In the second from top ($I_{Ca}$) and second from bottom (EPSC) panels, the solid black, blue and red lines are the average traces of $Otof^{WT}$ (n=18), $Otof^{D1060A}$ (n=9) and $Otof^{D990-996A}$ (n=20) mutants, respectively. Individual traces are displayed as grey thin lines. The bottom panel shows $Q_{EPSC}$ traces (solid lines) overlayed by exponential functions (dashed lines). **B-E**: Box plots of synaptic release parameters $Otof^{WT}$, $Otof^{D1060A}$ and $Otof^{D990-996A}$ IHCs. **B:** $Q_{Ca}$, **C:** EPSC latency, defined as the time interval between the onset of the depolarizing step and the first occurrence of 10% of the peak amplitude of EPSC. **D.** The size of the RRP estimated as the amplitude (A) of the exponential fit. **E.** $\tau_{depletion}$: RRP depletion time constant of the exponential function.

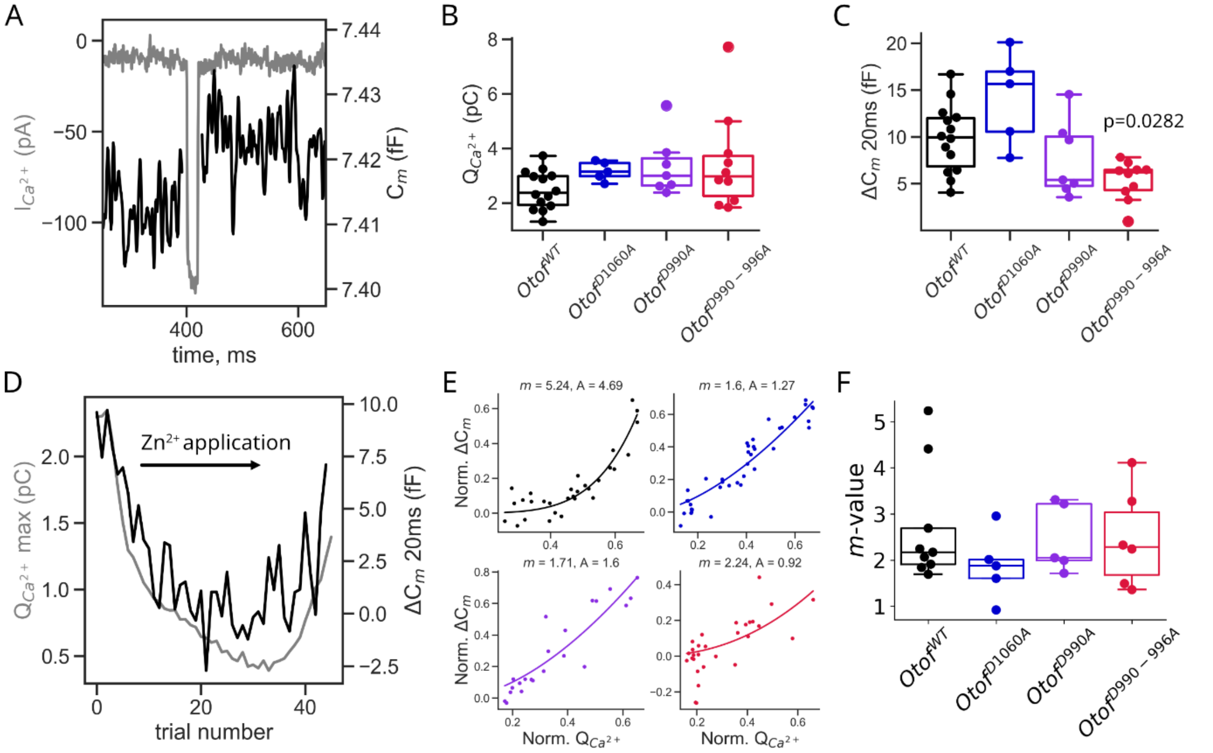


**Supplementary Figure S7. IHC membrane capacitance measurements in the Otoferlin $C_2D$ mutants.** **A.** Exemplary traces of $Ca^{2+}$ current ($I_{Ca}$, grey) and cell membrane capacitance ($C_m$, black) in response with responses to 20ms depolarisation to –14 mV. **B.** Comparison of the integrated $Ca^{2+}$ current ($Q_{Ca}$) in control (n = 14) and mutant IHCs (n = 5 for $Otof^{D1060A}$, n = 7 for $Otof^{D990A}$, n = 10 for $Otof^{D990-996A}$). The box boundaries represent the first and third quartiles of the data distribution, and the horizontal line within the box indicates the median. The whiskers extend to the most extreme observations within 1.5 times the interquartile range (IQR) below the first quartile and above the third quartile. Observations beyond the whiskers are plotted individually as outliers. No significant differences were found ($p = 0.1320$). **C.** Comparison of IHC $C_m$ increments in response to 20 ms stimulation in control (n = 14) and mutant mice (n = 5 for $Otof^{D1060A}$, n = 7 for $Otof^{D990A}$, n = 10 for $Otof^{D990-996A}$). The box boundaries represent the first and third quartiles of the data distribution, and the horizontal line within the box indicates the median. The whiskers extend to the most extreme observations within 1.5 times the interquartile range (IQR) below the first quartile and above the third quartile. Observations beyond the whiskers are plotted individually as outliers. Response was significantly reduced in $Otof^{D990-996A}$ mice ($p = 0.0282$) but not in $Otof^{D1060A}$ ($p = 0.4867$) and $Otof^{D990A}$ ($p = 0.4663$). **D.** An exemplary trace of decrease in $Ca^{2+}$ current influx and exocytotic capacitance changes in response to gradual perfusion of $Zn^{2+}$ into the patch-clamp chamber. **E.** Exemplary fits to the data from $Zn^{2+}$ application described in D for every investigated genotype. The fit of the power function $\Delta C_m = A*(Q_{Ca})^m$ was performed to the normalised data with a cutoff of 70% $Q_{Ca}$ to avoid effects of partial RRP depletion. **F.** Comparison of cooperativity values m derived from capacitance measurements between control (n = 9) and mutant mice (n = 4 for $Otof^{D1060A}$, n = 5 for $Otof^{D990A}$, n = 6 for $Otof^{D990-996A}$). The box boundaries represent the first and third quartiles of the data distribution, and the horizontal line within the box indicates the median. The whiskers extend to the most extreme observations within 1.5 times the interquartile range (IQR) below the first quartile and above the third quartile. Observations beyond the whiskers are plotted individually as outliers. No significant differences were found ($p = 0.5108$).

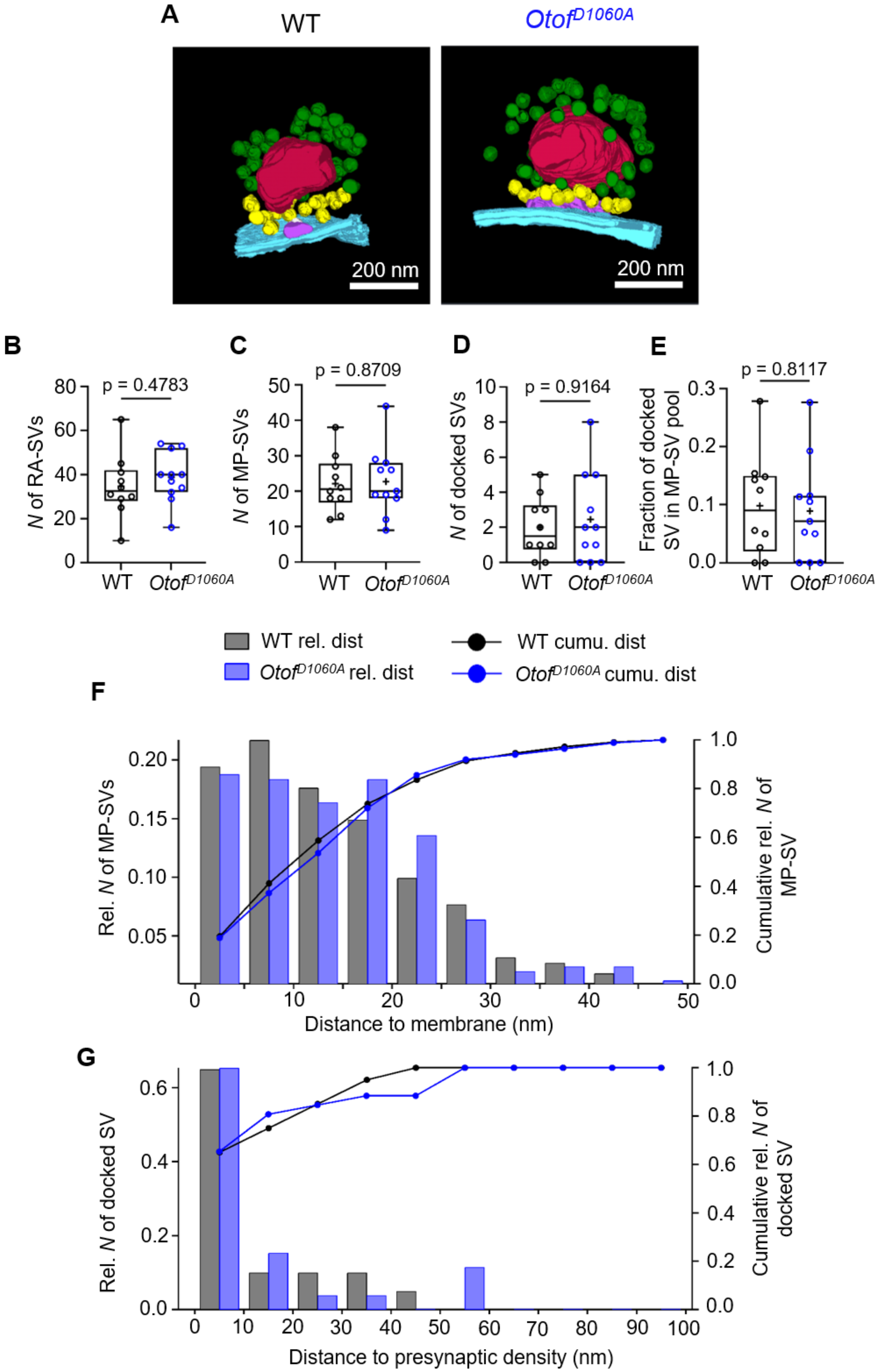

A
WT
$Otof^{D1060A}$
200 nm
200 nm
B
N of RA-SVs
80
60
40
20
0
p = 0.4783
WT
$Otof^{D1060A}$
C
N of MP-SVs
50
40
30
20
10
0
p = 0.8709
WT
$Otof^{D1060A}$
D
N of docked SVs
10
8
6
4
2
0
p = 0.9164
WT
$Otof^{D1060A}$
E
Fraction of docked SV in MP-SV pool
0.3
0.2
0.1
0.0
p = 0.8117
WT
$Otof^{D1060A}$
WT rel. dist
$Otof^{D1060A}$ rel. dist
WT cumu. dist
$Otof^{D1060A}$ cumu. dist
F
Rel. N of MP-SVs
0.20
0.15
0.10
0.05
Cumulative rel. N of MP-SV
1.0
0.8
0.6
0.4
0.2
0.0
0 10 20 30 40 50
Distance to membrane (nm)
G
Rel. N of docked SV
0.6
0.4
0.2
0.0
Cumulative rel. N of docked SV
1.0
0.8
0.6
0.4
0.2
0.0
0 10 20 30 40 50 60 70 80 90 100
Distance to presynaptic density (nm)

#### Supplementary Figure S8. The $Otof^{D1060A}$ mutation in the C2D domain does not change SV number and distribution at ribbon synapses

**A.** Representative reconstructed tomograms of the ribbon synapse from an $Otof^{D1060A}$ animal and a WT control. The ribbon is rendered in magenta, the presynaptic density (PD) in purple, and the active zone membrane in light blue. SVs are classified into two pools, ribbon-associated (RA-SV, green), membrane-proximal (MP-SV, yellow), the latter includes the sub-pool of docked SVs (white, rare and none visible in these tomograms). Scale bar: 200 nm. **B.** Number ($N$) of RA-SVs per ribbon synapse. The numbers were not significantly different in IHCs of $Otof^{D1060A}$ animals compared to WT ($N_{wt} = 34.70 \pm 4.52$, $n = 10$ ribbons, $N_{animals} = 2$ vs. $N_{mut} = 38.82 \pm 3.44$, $n = 11$ ribbons, $N_{animals} = 3$, Welch’s t-test: $p > 0.05$). **C.** Number ($N$) of MP-SVs per ribbon synapse. The numbers were not significantly different in IHCs of $Otof^{D1060A}$ animals compared to WT ($N_{wt} = 22.10 \pm 2.51$, $n = 10$ ribbons vs. $N_{mut} = 22.73 \pm 2.86$, $n = 11$ ribbons, Welch’s t-test: $p > 0.05$). **D.** Number ($N$) of docked SVs per ribbon synapse. The numbers were not significantly different in IHCs of $Otof^{D1060A}$ animals compared to WT ($N_{wt} = 2.00 \pm 0.54$, $n = 10$ ribbons vs. $N_{mut} = 2.46 \pm 0.78$, $n = 11$ ribbons, Welch’s t-test: $p > 0.05$). **E.** Fraction of docked SVs in the MP-SV pool per ribbon synapse. The fractions were not significantly different in IHCs of $Otof^{D1060A}$ animals compared to WT ($Fraction_{wt} = 0.10 \pm 0.03$, $n = 10$ ribbons vs. $Fraction_{mut} = 0.09 \pm 0.03$, $n = 11$ ribbons, Welch’s t-test: $p > 0.05$). **F.** Distance of MP-SVs to the active zone membrane, histogram with bins of 5 nm for WT (gray) and $Otof^{D1060A}$ (blue) and cumulative distribution (WT: black, $Otof^{D1060A}$: blue). The distances were not significantly different in IHCs of $Otof^{D1060A}$ animals compared to WT ($distance_{wt} = 14.52 \pm 0.72$ nm, $n = 221$ MP-SVs vs. $distance_{mut} = 14.93 \pm 0.67$ nm, $n = 250$ MP-SVs, Mann-Whitney test: $p > 0.05$). **H**. Distance of docked SVs to the PD, histogram with bins of 10 nm for WT (gray) and $Otof^{D1060A}$ (blue) and cumulative distribution (WT: black, $Otof^{D1060A}$: blue). The distances were not significantly different in IHCs of $Otof^{D1060A}$ animals compared to WT ($distance_{wt} = 11.08 \pm 3.07$ nm, $n = 20$ docked SVs vs. $distance_{mut} = 12.61 \pm 3.69$ nm, $n = 26$ docked SVs, Mann-Whitney test: $p > 0.05$).

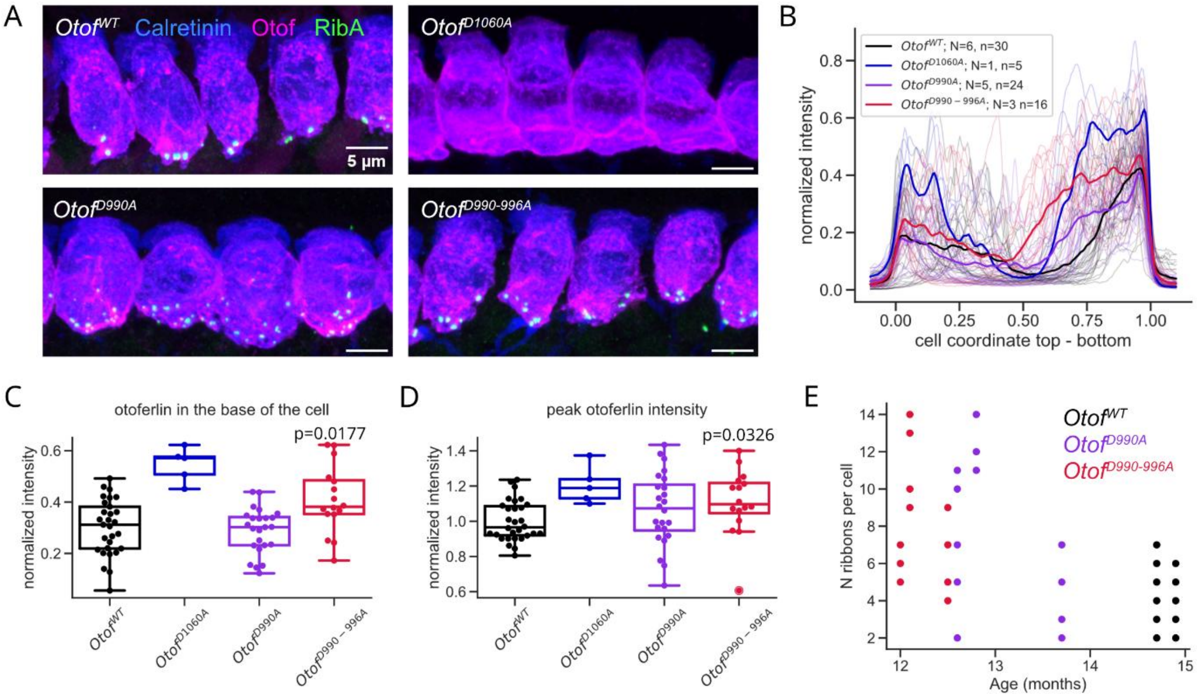


**Supplementary Figure S9. Immunohistochemistry of organs of Corti of one-year-old *Otof* mutants reveals normal expression and synapse number.**

**A.** Exemplary images of mutant and control IHCs stained for calretinin (blue), otoferlin (Otof, magenta), and Ribeye (RibA, marking the synaptic ribbons, green, missing in $Otof^{D1060}$), processed and imaged under the same conditions. The scale bar indicates the distance corresponding to 5 µm. **B.** Line profiles of otoferlin immunofluorescence intensities in mutant and control IHCs. All genotypes showed a basal membrane peak of otoferlin expression (the top of the cell corresponds to cell coordinate 0, and the basal membrane – to coordinate 1). The intensities were normalized to the WT peak values (D) averaged among the samples stained and imaged in parallel. **C.** Quantification of otoferlin expression in the base of the IHC (cell coordinate 0.8-0.9 in WT and mutant mice as shown in B. The box boundaries represent the first and third quartiles of the data distribution, and the horizontal line within the box indicates the median. The whiskers extend to the most extreme observations within 1.5 times the interquartile range (IQR) below the first quartile and above the third quartile. Observations beyond the whiskers are plotted individually as outliers. The intensities were normalized to the WT peak values (D) averaged among the samples stained in parallel. Otoferlin immunofluorescence in $Otof^{D990-996A}$ IHCs was significantly higher than in WT IHCs. Statistical tests for $Otof^{D1060A}$ were not performed due to low sample size. **D.** Quantification of peak otoferlin intensities in the imaged IHCs. The box boundaries represent the first and third quartiles of the data distribution, and the horizontal line within the box indicates the median. The whiskers extend to the most extreme observations within 1.5 times the interquartile range (IQR) below the first quartile and above the third quartile. Observations beyond the whiskers are plotted individually as outliers. The intensities were normalized to the WT values averaged among the samples stained in parallel. Otoferlin immunofluorescence in D990-996A mutants was significantly higher compared to WT (two-sided

Mann-Whitney test). Statistical tests for D1060A were not performed due to low sample size. **E.** The distribution of ribbon synapse number per IHC in $Otof^{\mathrm{WT}}$, $Otof^{\mathrm{D990}}$ and $Otof^{\mathrm{D990\text{-}996A}}$ mice estimated based on the RIBEYE immunofluorescence spots. $Otof^{\mathrm{WT}}$ IHCs tended to have lower synapse numbers but were also on average older than mutant mice at the time of organ collection.

**Supplementary Table S1. Data collection, refinement and validation statistics for the full-length human otoferlin-nanodisc complex**

| | Map M1<br>(lipid nanodisc complex,<br>25 mol% PS)<br>PDB 34WE/pdb_000034we<br>EMD-100199 | | |
|---|---|---|---|
| Data collection and processing | Dataset 1 ($20^o$ tilt) | Dataset 2 ($0^o$ tilt) | Dataset 3 ($0^o$ tilt) |
| Electron gun | X-FEG | X-FEG | X-FEG |
| Detector | Falcon4i | Falcon4i | Falcon4i |
| Magnification | 165,000 | 165,000 | 165,000 |
| Energy filter slit width (eV) | 10 | 10 | 10 |
| Voltage (kV) | 300.0 | 300.0 | 300.0 |
| Dose rate ($e^-/A^2/s$) | 14.02 | 14.10 | 14.28 |
| Electron exposure on sample ($e^-/A^2$) | 39.40 | 39.62 | 40.13 |
| Target defocus range (µm) | 1.0-2.0 | 1.0-2.0 | 1.0-2.0 |
| Calibrated pixel size (Å) | 0.72 | 0.72 | 0.72 |
| Symmetry imposed | C1 | C1 | C1 |
| Collected movies (no.) | 8,119 (8,027) | 3,482 (3,409) | 2,264 (2,200) |
| Initial particle images (no.) | 2,446,776 | 1,203,893 | 562,333 |
| Final particle images (no.) | 331,394 | | |
| Map resolution at FSC=0.143 (Å) | 2.63 | | |
| Refinement | | | |
| Initial model used | PDB 9QE2, 9SEA, 9SFL | | |
| Model resolution (Å) | 2.8 | | |
| Model resolution at FSC=0.5 (Å) | 2.88 | | |
| Map sharpening B factor ($Å^2$) | -95.5 | | |
| Model composition | | | |
| Non-hydrogen atoms | 12495 | | |
| Protein residues | 1546 | | |
| Ligands | 2x PS | | |
| Waters | 1 | | |
| Ions | 9x $Ca^{2+}$ | | |
| *B* factors ($Å^2$) | | | |
| Protein (min/max/mean) | 63.57/236.71/119.37 | | |
| Ligand (min/max/mean) | 87.75/162.44/121.23 | | |
| Water | 84.94 | | |
| R.m.s. deviations | | | |
| Bond lengths (Å) | 0.004 | | |
| Bond angles ($^o$) | 0.843 | | |
| Validation | | | |
| Molprobity score | 0.77 | | |
| Clashscore | 0.24 | | |
| Rotamer outliers (%) | 0.59 | | |
| Cβ outliers (%) | - | | |
| CaBLAM outliers (%) | 2.17 | | |
| Ramachandran plot | | | |
| Favored (%) | 97.00 | | |
| Allowed (%) | 2.93 | | |
| Disallowed (%) | 0.07 | | |

### Supplementary Table S2. Selected patient- associated substitutions in human otoferlin and their predicted structural consequences.

Selected list of patient substitutions, their phenotypes, and mapping on the full-length human otoferlin cryo-EM structure. The structural consequences of patient-associated substitutions were predicted with ThermoMPNN, DUET/SDM/mCSM, and PremPS. Their scores, expressed as $\Delta\Delta G^o$ (the difference in the free energy of unfolding between the wild type and a mutant variant), are indicated. For ThermoMPNN and PremPS, a higher positive $\Delta\Delta G^o$ score indicates a greater predicted destabilizing effect of a given patient substitution.

| | PMID of ref./ Substitution | Residue | Domain | Phenotype | Zygosity | ThermoMPNN $\Delta\Delta G$ (kcal/mol) | DUET $\Delta\Delta G$ (kcal/mol) | SDM $\Delta\Delta G$ (kcal/mol) | mCSM $\Delta\Delta G$ (kcal/mol) | PremPS $\Delta\Delta G$ (kcal/mol) | Structural consequence |
|---|---|---|---|---|---|---|---|---|---|---|---|
| 1 | 31095577<br>c.650A>G | p.D217G | $C_2A$-$C_2B$ linker | Mild | Comp het (p.A1802V) | NA | | | | | |
| 2 | 18381613<br>c.765G>C | p.Q255H | $C_2B$ (β1 strand, $C_2B$-$C_2F$ interface) | | | 1.02 | -0.71 | 0.30 | -0.91 | 0.97 | $C_2B$-$C_2F$ interface, possible disruption of polar contacts (D304, $C_2B$ β4 strand) |
| 4 | 12127154<br>c.1469C>A | p.P490Q | $C_2C$ | Profound | Comp het (p.I515T) | 0.83 | -1.63 | -1.34 | -1.66 | 1.49 | |
| 5 | 16371502<br>c.1544T>C | p.I515T | $C_2C$ | Profound | Comp het (p.P490Q) | 2.49 | -2.99 | -3.36 | -2.67 | 1.81 | hydrophobic core destabilization |
| 6 | 30073893;30303587<br>c.1550T>C | p.L517P | $C_2C$ | Profound | Comp het (p.I1967del) | 2.08 | -2.17 | -2.89 | -1.71 | 2.20 | hydrophobic core destabilization |
| 7 | 19250381<br>c.1780G>A | p.E594K | $C_2C$-$C_2CD$ linker | | | 0.58 | -0.03 | -0.61 | -0.23 | 0.44 | surface residue, polar contact (Q481, $C_2C$ β4 strand), likely not disrupted |
| 8 | 19461658<br>c.1841G>A | p.G614E | $C_2CD$ (β1 strand) | Mild | Comp het (p.R1080P) | 1.61 | -1.05 | -2.17 | -0.94 | 1.69 | possible destabilization of hydrophobic core interactions within the $C_2CD$ domain |
| 9 | 26818607<br>c.2093G>C | p.R698T | $C_2CD$ loop 2 ($C_2CD$-$C_2D$ interface) | | | -0.15 | 0.10 | -0.36 | -0.01 | 0.25 | surface residue, $C_2CD$-$C_2D$ interface |
| 11 | 19461658;20301429<br>c.3239G>C | p.R1080P | $C_2D$ | Mild | Comp het (p.G614E) | 1.74 | -1.90 | -3.31 | -1.08 | 1.41 | |
| 12 | 19250381<br>c.3269C>A | p.A1090E | $C_2D$ | | | 1.97 | -2.00 | -2.29 | -1.81 | 1.46 | |
| 13 | 26818607<br>c.4493T>A | p.V1498E | $C_2F$ (core) | | | 3.46 | -1.76 | -3.34 | -1.40 | 2.72 | destabilization of hydrophobic core interactions within the $C_2F$ domain |
| 14 | 34424407<br>c.4498C>T | p.R1500W | $C_2F$ (β1 strand, FerI, | | | 0.88 | -0.13 | 0.88 | -0.26 | 0.96 | possible impact on the $C_2F$-FerI-$C_2E$ (anchor loop) interface |

| | | | | | | | | | | | |
|---|---|---|---|---|---|---|---|---|---|---|---|
| | | | anchor loop interface) | | | | | | | | |
| 15 | 16226319<br>c.4505C>T | p.T1502M | $C_2F$ | | | 0.81 | 0.33 | 0.22 | 0.20 | 0.31 | |
| 16 | 38066594<br>c.4718T>C | p.I1573T | $C_2F$ | Mild to profound | Hom and Comp het (p. Ala1377Argfs*142) | 2.52 | -2.81 | -3.26 | -2.50 | 1.83 | |
| 17 | 24001616<br>c.4748G>A | p.R1583H | $C_2F$ | | | 1.15 | -2.06 | -0.52 | -1.99 | 1.83 | |
| 18 | 34692690<br>c.4882C>A | p.P1628T | $C_2F$ (dsRBD-like) | Mild | Comp het (p.E1700G) | 2.15 | -1.41 | -0.87 | -1.54 | 1.04 | |
| 19 | 23525850<br>c.4960G>C | p.G1654R | $C_2F$ (dsRBD-like) | | | 1.23 | -0.71 | -3.98 | -0.43 | 0.85 | surface residue |
| 20 | 19461658<br>c.4960G>A | p.G1654S | $C_2F$ (dsRBD-like) | | | 1.27 | -1.09 | -4.30 | -0.64 | 0.65 | surface residue |
| 21 | 36672845<br>c.4981G>A | p.E1661K | $C_2F$ (dsRBD-like) | | | 2.00 | -1.07 | -2.07 | -0.92 | 0.97 | surface residue |
| 22 | 19250381<br>c.5197G>A | p.E1733K | $C_2G$ | | | 1.08 | -0.91 | -0.15 | -1.16 | 0.91 | |
| 23 | 27621663<br>c.5332G>T | p.V1778F | $C_2G$ | Mild to moderate | Hom | 1.61 | -0.90 | -0.29 | -0.93 | 0.56 | |
| 24 | 31095577<br>c.5374C>T | p.R1792C | $C_2G$ | | | NA | -2.09 | -1.11 | -1.93 | 1.13 | |
| 25 | 31095577<br>c.5405C>T | p.A1802V | $C_2G$ (β-hairpin) | Mild | Comp het (p.D217G) | 0.12 | 0.04 | 0.07 | -0.30 | 0.51 | surface residue |
| 26 | 22575033<br>c.5524G>A | p.D1842N | $C_2G$ ($Ca^{2+}$-binding site) | Moderate | Het | -0.34 | -0.76 | -0.03 | -0.98 | 0.59 | interfering with $Ca^{2+}$ binding of $C_2G$ |
| 27 | 30482216<br>c.5534G>A | p.G1845E | $C_2G$ | | | 2.05 | -1.43 | -2.08 | -1.32 | 1.48 | hydrophobic core destabilization |
| 28 | 19250381; 24053799<br>c.5567G>A | p.R1856Q | $C_2G$ (β6-β7 insertion) | | | 0.22 | -0.33 | -0.77 | -0.34 | 0.47 | surface residue, polar contact with Q1883 (β6-β7 insertion) possibly disrupted |
| 32 | 19250381<br>c.5816G>A | p.R1939Q | JM | | | 0.37 | -0.24 | -0.99 | -0.18 | 1.50 | possible disruption of the polar contact with D1777 ($C_2G$) |

**Supplementary Table S3. Sound-evoked firing responses of individuals SGNs recorded from $Otof^{WT}$, $Otof^{D1060A}$, $Otof^{D990A}$, and $Otof^{D990-996A}$ mutants**. Sound-evoked responses were recorded in response to 50 ms tone bursts, presented at characteristic frequency and 30 dB above threshold, repeated at 5Hz. Data from all recorded SGNs are shown in the first half of each section, while the second half shows the SGNs which were included in the forward-masking analysis (Figure 5), indicated in light blue. Statistically significant results are highlighted in light green. *The table includes previously published data (16): newly recorded all but $Otof^{WT}$ data, 8 $Otof^{D1060A}$ units, 23 $Otof^{D990A}$ units, and 19 $Otof^{D990-996A}$ that were previously published.

| Parameter | Genotype | N | n | mean | stdev | p-value |
|---|---|---|---|---|---|---|
| Spontaneous firing rate (spikes/s) | WT | 6 | 29 | 0.90 | 2.17 | NA |
| | D1060A | 4 | 17 | 0.35 | 0.57 | >0.9999 |
| | D990A | 6 | 45 | 0.56 | 2.90 | 0.2851 |
| | D990-996A | 4 | 24 | 0.25 | 0.35 | >0.9999 |
| | WT | 5 | 19 | 0.66 | 1.64 | NA |
| | D1060A | 3 | 11 | 0.39 | 0.58 | >0.9999 |
| | D990A | 5 | 24 | 0.93 | 3.96 | >0.9999 |
| | D990-996A | 4 | 14 | 0.29 | 0.38 | >0.9999 |
| Threshold (dB SPL) | WT | 6 | 29 | 50.00 | 18.65 | NA |
| | D1060A | 4 | 17 | 48.71 | 15.70 | 0.9874 |
| | D990A | 6 | 45 | 55.42 | 13.48 | 0.3494 |
| | D990-996A | 4 | 24 | 49.29 | 16.45 | 0.9971 |
| | WT | 5 | 19 | 50.05 | 20.45 | NA |
| | D1060A | 3 | 11 | 51.00 | 15.52 | >0.9999 |
| | D990A | 5 | 24 | 52.46 | 12.94 | >0.9999 |
| | D990-996A | 4 | 14 | 51.36 | 18.08 | >0.9999 |
| Median first spike latency (ms) | WT | 6 | 29 | 3.87 | 0.72 | NA |
| | D1060A | 4 | 17 | 4.09 | 0.61 | >0.9999 |
| | D990A | 6 | 45 | 5.32 | 0.80 | <0.0001 |
| | D990-996A | 4 | 24 | 5.77 | 1.25 | <0.0001 |
| | WT | 5 | 19 | 4.00 | 0.79 | NA |
| | D1060A | 3 | 11 | 4.04 | 0.66 | >0.9999 |
| | D990A | 5 | 24 | 5.24 | 0.69 | 0.0002 |
| | D990-996A | 4 | 14 | 5.86 | 1.51 | <0.0001 |
| Variance in first spike latency ($ms^2$) | WT | 6 | 29 | 1.09 | 1.75 | NA |
| | D1060A | 4 | 17 | 1.09 | 0.57 | >0.9999 |
| | D990A | 6 | 45 | 6.27 | 4.73 | <0.0001 |
| | D990-996A | 4 | 24 | 11.52 | 17.21 | <0.0001 |
| | WT | 5 | 19 | 1.37 | 2.11 | NA |
| | D1060A | 3 | 11 | 0.96 | 0.41 | >0.9999 |
| | D990A | 5 | 24 | 5.63 | 4.15 | <0.0001 |
| | D990-996A | 4 | 14 | 13.83 | 21.68 | <0.0001 |
| Onset firing rate (spikes/s) | WT | 6 | 29 | 731.60 | 207.44 | NA |
| | D1060A | 4 | 17 | 662.94 | 136.97 | >0.9999 |
| | D990A | 6 | 45 | 438.97 | 119.96 | <0.0001 |
| | D990-996A | 4 | 24 | 421.83 | 202.94 | <0.0001 |
| | WT | 5 | 19 | 687.39 | 205.13 | NA |
| | D1060A | 3 | 11 | 680.91 | 135.46 | >0.9999 |
| | D990A | 5 | 24 | 423.75 | 91.64 | <0.0001 |
| | D990-996A | 4 | 14 | 426.43 | 238.64 | 0.0002 |
| | WT | 6 | 29 | 171.64 | 50.56 | NA |

| | | | | | | |
| --- | --- | --- | --- | --- | --- | --- |
| Adapted firing rate (spikes/s) | D1060A | 4 | 17 | 159.19 | 39.99 | >0.9999 |
| | D990A | 6 | 45 | 125.47 | 48.31 | 0.0006 |
| | D990-996A | 4 | 24 | 134.89 | 79.74 | 0.0096 |
| | WT | 5 | 19 | 169.14 | 52.67 | NA |
| | D1060A | 3 | 11 | 162.12 | 33.13 | >0.9999 |
| | D990A | 5 | 24 | 118.59 | 30.48 | 0.0045 |
| | D990-996A | 4 | 14 | 136.19 | 89.54 | 0.0432 |
